# A Longitudinal Comparison of Human iPSC-derived Motor Neurons Against Embryonic and Fetal Neurogenesis Reveals Uneven Transcriptomic Fidelity

**DOI:** 10.64898/2026.12.04.771248

**Authors:** Changho Chun, Yeji Bae, Jenny L. Smith, Mark Bothwell, Divya Avnoor, Shao-En Ong, Ian A. Glass, Birth Defects Research Laboratory (BDRL), Alec S.T. Smith, David L. Mack

## Abstract

Spinal motor neuron differentiation from human induced pluripotent stem cells (iPSCs) was first demonstrated in 2008 and has since become a cornerstone of in vitro neuromuscular disease mechanistic studies. However, the developmental fidelity of iPSC-derived motor neurons (iPSC-MNs) relative to native spinal ventral horn-derived neurons remains poorly defined. This knowledge gap reflects a broader unresolved challenge: the absence of systematic, quantitative benchmarks that define how closely cells differentiated from iPSCs recapitulate their in vivo counterparts and where specific discordances lie. We address this through longitudinal single-cell RNA sequencing across 15 timepoints (day -1 to day 50), profiling 86,943 cells through their complete motor neurogenesis trajectory and benchmarking their transcriptional profiles against human embryonic and fetal spinal motor neurons spanning approximately 62 days of gestation. Post-mitotic development proceeds through temporally ordered transcriptional transitions. iPSC-MNs faithfully recapitulate embryonic motor neuron trajectories but do not reach the fetal transcriptomic stage of development after 50 days of culture post-induction. This gap is selective: cholinergic identity is reproduced with high fidelity and is the only program whose profile resembles fetal motor neurons more closely than embryonic ones; lineage specification is reproduced at the stage where it is active; and axon growth and guidance, synapse assembly, and ion channel and excitability programs show limited concordance, implicating non-cell-autonomous developmental signals as candidate drivers of incomplete post-specification maturation. As iPSC-MNs are increasingly used to model neuromuscular disease, we asked whether the developmental timing of disease-associated gene expression aligns with a specific maturation stage. Disease-associated genes are activated gene by gene rather than by disease category: within the amyotrophic lateral sclerosis, Charcot-Marie-Tooth disease, and spinal muscular atrophy gene sets, some genes peak early and others only at day 40-50, indicating that the transcriptional context of a given disease program depends on the developmental stage at which the culture is examined. Conditioned medium from human fetal skeletal myotubes enhanced spontaneous electrophysiological activity, increasing firing and bursting, and transcriptionally remodeled extracellular matrix and cholesterol-synthesis programs while leaving synaptic and ion-channel gene programs unchanged. This selective response separates deficits that respond to secreted signals from those that likely depend on physical contact, patterned activity, or glial input. These findings reframe iPSC-MN maturity from a single measure of how far a culture has progressed into a program-by-program account of which developmental programs are concordant with human development, at what fidelity, and which remain to be driven.

## 1. Introduction

Some of the most devastating neurological diseases in humans, including amyotrophic lateral sclerosis (ALS), spinal muscular atrophy (SMA), and Charcot-Marie-Tooth disease (CMT) affect spinal motor neurons.^1–5^ Their selective vulnerability and the inaccessibility of living human spinal cord tissue have driven efforts to derive equivalent neurons from human induced pluripotent stem cells (iPSCs). Since the first iPSC-to-motor-neuron differentiation protocol was reported in 2008, iPSC-derived spinal motor neurons (iPSC-MNs) have become the dominant cell model for human neuromuscular disease modeling and therapeutic screening.^6–20^ However, the foundational assumption sustaining this paradigm, that iPSC-MNs accurately recapitulate the developmental trajectory of their native counterparts during gestation, has not been systematically tested.^21–25^

This knowledge gap has significant implications. Spinal motor neuron maturation in vivo is driven by exquisitely coordinated signals from skeletal muscle, glia, interneurons, and activity-dependent pathways that conventional in vitro protocols do not provide. The field has nonetheless proceeded to the downstream use of iPSC-MNs in disease modeling and drug discovery applications, which could have deleterious consequences if the in vitro models do not fully recapitulate all aspects of motor neuron specification and physiology. Indeed, ALS-associated phenotypes in iPSC-MNs, such as intrinsic hyperexcitability, are reproducible only after extended maturation and vary considerably across protocols and laboratories, and the field has broadly noted that these cells do not appear to mature into fully functional adult motor neurons.^26–30^ Bulk transcriptomic comparisons have similarly suggested that iPSC-MNs resemble fetal rather than adult spinal motor neurons^22,24,31,32^, but whether this reflects a uniform developmental lag or selective deficits in specific gene programs, and where along the developmental trajectory maturation stalls, has not been resolved. Similarity is typically checked on the basis of canonical marker expression alone, without establishing where iPSC-MNs fall on a human developmental trajectory or whether the programs driving functional maturation are actually engaged in these cells. In most cases, marker positivity establishes lineage commitment, but gives little information on their developmental stage. Without knowing where iPSC-MNs fall along the in vivo developmental axis or which biological programs are faithfully reproduced versus absent, it is difficult to interpret negative disease phenotypes, analyze maturation-sensitive functional readouts, or rationally design the introduction of additional cues to drive further maturation in vitro. The problem is compounded if disease-associated genes are gated behind transcriptional thresholds that current protocols have not achieved.^24,32–34^

To address this knowledge gap, we performed longitudinal single-cell RNA sequencing across 15 timepoints (Day −1 to 50) in a single-batch differentiation of WTC11 iPSCs, profiling 86,943 cells, using our established motor neuron differentiation protocol^35^, and benchmarked the resulting atlas against *in vivo* human spinal motor neurons spanning embryonic Carnegie stages 12-19 and following post-conception days 49-88. This places each *in vitro* timepoint within a continuous human developmental coordinate system and resolves maturation fidelity at the level of defined transcriptional programs rather than aggregate marker expression.

Together, these findings demonstrate that the developmental deficit of iPSC-MNs is selective rather than global: motor neuron identity and lineage specification are established with high fidelity, whereas the transcriptional programs governing axon guidance, synaptic connectivity, and intrinsic excitability remain incompletely activated. Because disease-associated genes are expressed in a stage-specific manner across this trajectory, their absence in an iPSC-MN assay reflects incomplete developmental progression rather than the absence of disease-relevant biology, and the stage at which a given disease program becomes accessible differs from gene to gene, even within a disease category. Muscle-derived soluble cues enhance the spontaneous electrophysiological activity of iPSC-MNs, increasing firing and bursting, and transcriptionally remodel extracellular matrix and cholesterol-synthesis programs while leaving synaptic and ion-channel gene programs unchanged, separating deficits that respond to secreted signals from those that likely depend on physical contact, patterned activity, or glial input.

## 2. Results

### 2.1 Directed differentiation of WTC11 iPSCs produces functional spinal motor neurons with stage-appropriate molecular and electrophysiological hallmarks

To generate a high-resolution transcriptomic atlas for human motor neurogenesis, we differentiated the WTC11 iPSC line into spinal motor neurons (iPSC-MNs) using a well-characterized, small molecule-based stepwise protocol adapted from Chun et al.^35,36^ (**Fig. 1A**). WTC11 is widely used across large-scale functional genomics and stem cell consortia, making it a suitable reference line for a dataset intended to be integrated with existing human iPSC benchmarks.^37–40^

**Figure 1.**
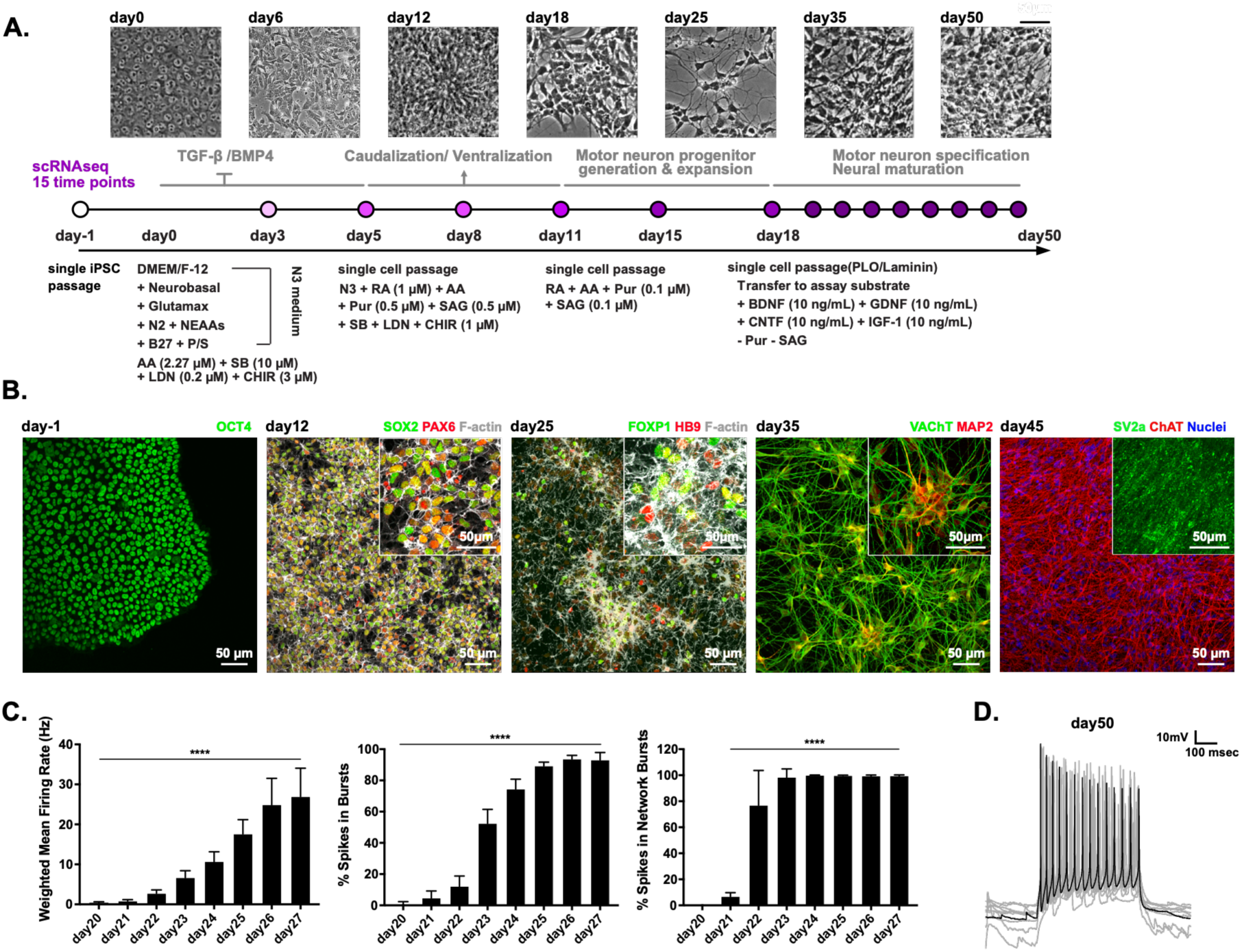
Small molecule-based differentiation protocol and phenotypic validation of human iPSC-derived spinal motor neurons (iPSC-MNs) (A) Schematic of the differentiation protocol used to generate spinal motor neurons (MNs) from human induced pluripotent stem cells (iPSCs). Single-cell passaged iPSCs (Day −1) were sequentially induced through four phases: (1) neuralization, (2) caudalization and ventralization, (3) motor neuron progenitor (MNP) generation and expansion, and (4) motor neuron specification and neuronal maturation. Representative phase-contrast images show morphological development of cells at critical timepoints during differentiation. Circles denote the 15 time points (day −1, 3, 5, 8, 11, 15, 18, 21, 24, 27, 30, 35, 40, 45, 50) at which cells were sampled for single-cell RNA sequencing. Scale bar, 50 µm. (B) Immunofluorescence validation of stage-specific lineage markers along the differentiation trajectory. day −1: Pluripotency of starting iPSC colonies. day 12: Neuroepithelial/neural progenitor identity with F-actin counterstain. day 25: Postmitotic spinal motor neuron identity with a lateral motor column (LMC)-like signature and F-actin counterstain. day 35: Cholinergic neurotransmitter phenotype in MAP2-positive dendritic networks. day 45: Cholinergic motor neurons (ChAT) with DAPI nuclear counterstain, and presynaptic vesicle protein SV2A (inset). Scale bars, 50 µm. (C) Early functional development of iPSC-MN networks measured using multi-electrode arrays (MEAs) from day 20 to day 27. Weighted mean firing rate (left), the percentage of spikes occurring within single-electrode bursts (middle), and the percentage of spikes participating in synchronized network bursts (right). Data are presented as mean ± SEM (n = 8 wells per timepoint, collected across 3 independent differentiations). ****P < 0.0001, one-way ANOVA, Day 20 vs Day 27. (D) Representative whole-cell current-clamp recording from a Day 50 iPSC-MN. Sustained depolarizing current injection elicited repetitive trains of action potentials (gray traces, individual sweeps across stepped current injections; black trace, representative response at the indicated step), demonstrating intrinsic excitability at late stages.

Differentiation fidelity was confirmed at each key lineage transition by stage-specific immunocytochemistry (**Fig. 1B**). Pluripotency at day −1 was confirmed by dominant OCT4 expression. Following neuroectodermal induction (day 0 to day 4) and subsequent spinal patterning (day 5 to day 10), cells acquired a SOX2+/PAX6+ neural progenitor identity. By day 25, cells co-expressed the ventral spinal motor neuron markers FOXP1 and HB9, confirming successful motor neuron specification. Cholinergic specification was further evidenced by VAChT expression at day 35, and by day 45, the cells expressed both SV2A and ChAT, confirming definitive cholinergic motor neuron identity. Critically, for the single-cell time course, this protocol intentionally omitted neuronal enrichment reagents such as Compound E or CultureOne, which remove proliferating non-neuronal and progenitor populations from culture. This decision was made to preserve the full cellular heterogeneity intrinsic to current in vitro differentiation systems, enabling unbiased longitudinal profiling of lineage emergence and off-target populations as they naturally arise, rather than obscuring them through artificial selection. To assess the functional development of iPSC-MNs, we performed longitudinal multi-electrode array (MEA) recordings alongside end-point single-cell patch-clamp electrophysiology (**Fig. 1C, 1D)**. MEA recordings revealed a progressive increase in spontaneous firing rates over the differentiation period, with the proportion of spikes organized into bursts rising until approximately day 25 and plateauing thereafter. Network bursts became prominent from day 23, indicating the development of synaptic connectivity from this point onward. End-point patch-clamp recordings at day 45-50 confirmed intrinsic excitability, with cells demonstrating repetitive action potential firing in response to depolarizing current injection. Together, these data establish that our differentiation protocol robustly recapitulates the canonical development of iPSC-derived spinal motor neurons, providing a well-validated foundation for the transcriptomic analyses described below.

### 2.2 Single-batch longitudinal scRNA-seq resolves 17 transcriptionally distinct cell populations spanning the full developmental trajectory of human motor neurogenesis

To construct a high-resolution map of human motor neuron development, we performed longitudinal scRNA-seq across 15 developmental timepoints from day −1 to day 50, derived from a single differentiation to minimize differentiation-batch effects (**Fig. 2A**). The overall computational framework proceeded in three stages: preprocessing and quality control, developmental trajectory mapping, and systematic transcriptomic comparison against in vivo reference data **(Fig. S1)**. After quality control filtering, doublet removal, and ambient RNA correction, 86,943 cells passed all thresholds (mean: 5,796 cells per timepoint; median gene detection: 3,968 genes per cell, averaged across timepoints), with a marked reduction in cell recovery and gene detection at days 5 and 8, attributable to the observed fragility of cells undergoing neuroepithelial transition **(Fig. S2)**.

**Figure 2.**
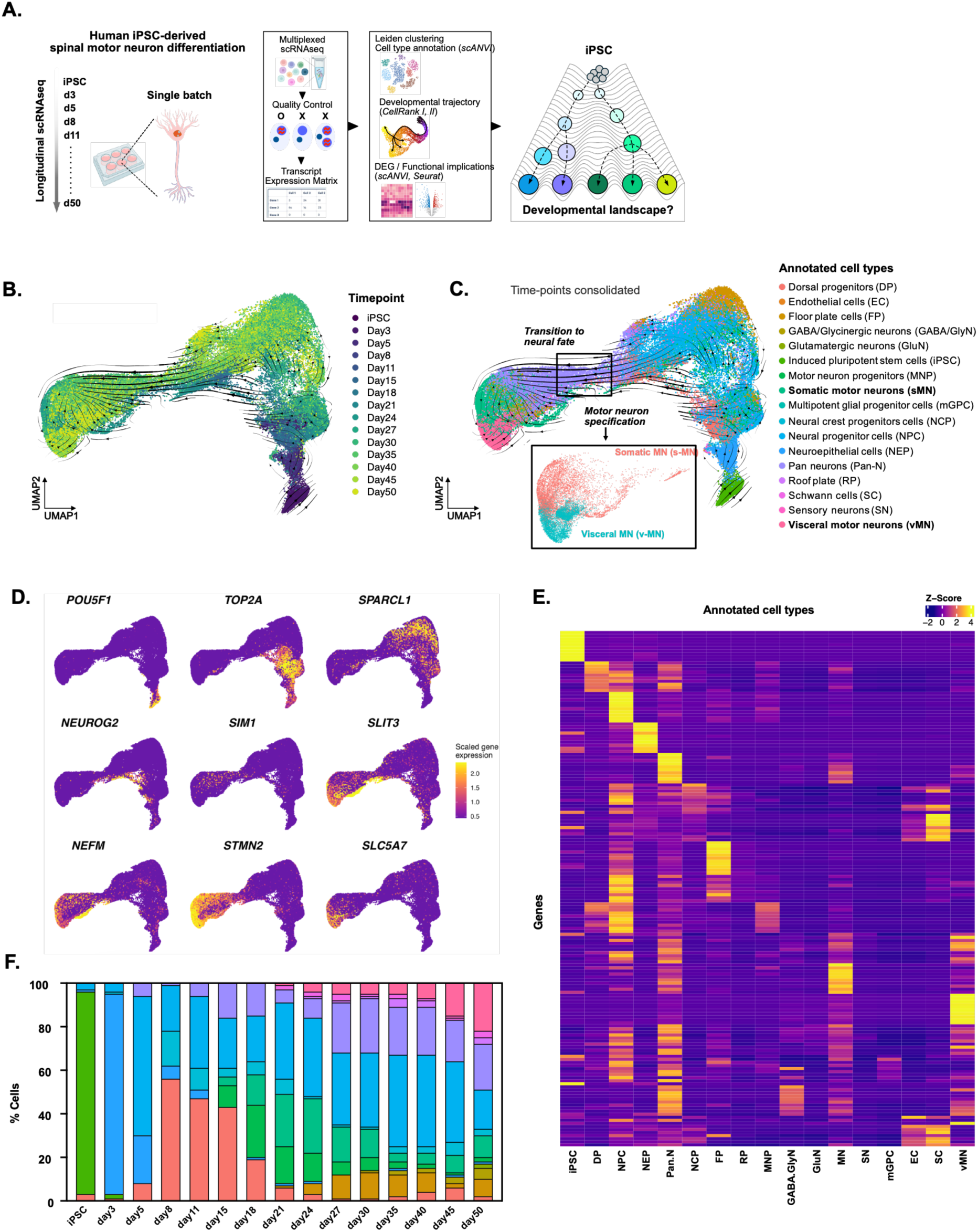
Single-cell transcriptomic profiling of human iPSC-derived spinal motor neuron differentiation reveals dynamic cellular heterogeneity and defined developmental trajectories (A) Overview of the longitudinal scRNAseq framework. Human iPSC-derived cells were collected across 15 time points (day −1 to day 50) in a single differentiation batch processed in three sequential library pools. Transcript expression matrices were subjected to quality control, followed by Leiden clustering and cell type annotation using scANVI, developmental trajectory inference using CellRank I and II combined with scVelo, and differentially expressed gene (DEG) analysis (Wilcoxon rank-sum test in Seurat v5 and Scanpy), to reconstruct the developmental landscape of spinal motor neuron differentiation. (B) UMAP embedding of 86,943 cells, colored by collection time point (day −1 to day 50), illustrating the progressive transcriptional divergence of cell populations over the course of differentiation. RNA velocity vectors (black arrows) indicate the inferred direction of transcriptional state transitions. (C) UMAP re-colored by annotated cell type identity (17 populations) generated throughout the differentiation, with RNA velocity vectors overlaid. Two major transitions are highlighted: an early shift from early progenitors toward neural fate, and a subsequent wave of motor neuron specification. Inset shows resolution of somatic motor neurons (sMN) and visceral motor neurons (vMN) within the broader motor neuron cluster. (D) Feature plots displaying scaled expression of representative marker genes projected onto the UMAP. (E) Heatmap of Z-score normalized mean expression of the top 10 positive marker genes per cell type (Seurat FindAllMarkers) across all 17 annotated cell types, demonstrating transcriptionally distinct identities for each population along the differentiation continuum. MN, somatic motor neurons. (F) Stacked bar chart depicting the relative proportion of each annotated cell type at each sampled time point (day −1 to day 50). The progressive depletion of iPSC and progenitor populations and the subsequent emergence of motor neuron and other neuronal populations illustrate the temporal kinetics of differentiation-driven population dynamics. The color code of each cell type is the same as in (C).

Cell type annotation was performed using a reference-guided scVI/scANVI framework trained on two published human spinal cord atlases^41,42^, with 75% of cells assigned at a prediction confidence of 0.7 or higher **(Fig. S3)**. RNA velocity-informed UMAP embedding of the full dataset revealed a coherent, directional flow from pluripotent stem cells at day −1 through successive progenitor intermediates to terminally differentiated neurons by day 50 (**Fig. 2B**). Unsupervised Leiden clustering followed by scANVI-based label transfer identified 17 transcriptionally distinct cell populations (**Fig. 2C**). These encompassed the full spectrum of expected lineages: iPSCs, neuroepithelial cells (NEP), neural progenitor cells (NPC), motor neuron progenitors (MNP), somatic motor neurons (sMN), and visceral motor neurons (vMN) constituted the principal motor neuron axis, alongside co-emerging off-target populations including dorsal progenitors, floor plate, roof plate, pan-neurons, GABAergic, glutamatergic, and sensory neurons, neural crest progenitors, glial progenitors, Schwann cells, and endothelial cells. Higher-resolution analysis within the MN compartment resolved sMN and vMN as molecularly distinct subtypes; hereafter, MN refers to both.

CellRank flow analysis showed the expected topology of lineage commitment: iPSCs transitioned predominantly through NEP toward NPC, which acted as the major branch point toward MNP and off-target fates, while MNPs transitioned predominantly toward sMN **(Fig. S4A)**. Cell type identities were validated by canonical marker expression projected onto the UMAP: POU5F1 (OCT4) marked iPSCs, NEUROG2 delineated the neurogenic progenitor zone, SLC5A7 confirmed cholinergic MN identity, and NEFM and STMN2 labeled post-mitotic neurons (**Fig. 2D, 2E)**. Temporal composition analysis demonstrated a highly ordered succession of lineage states, with iPSC dissolution by day 3, NEP/NPC dominance through day 11, MNP expansion between days 15 and 21, and progressive MN accumulation from day 24 onward. Beyond day 24, however, the MN fraction plateaued and then declined toward the later timepoints. vMN, first appreciable from day 21, expanded progressively through day 50, while a pan-neuronal population, emerging around day 5, expanded most sharply after day 27; together, these became among the most abundant populations by day 50 (**Fig. 2F**).

Lineage driver analysis identified temporally ordered gene cascades underlying each terminal fate **(Fig. S4B, S5)**. For sMN, early drivers (SCG3, STMN1) gave way to neuronal and synaptic genes (STMN2, NEFL, SYP, VAMP2) as cells converged on terminal identity. The two vMN substates were distinguished by markedly different driver programs: vMN2 shared substantial overlap with the sMN driver set, suggesting a molecularly close somatic variant, whereas vMN1 was defined by synaptic organizers and cell adhesion molecules (CNTNAP2, NRXN1, LRRTM4) alongside glutamate receptor subunits, pointing to a functionally distinct synaptic identity with specialized connectivity properties.

### 2.3 The post-mitotic motor neuron transcriptome is remodeled through temporally ordered transcriptional programs encoding progressive functional specialization and disease-relevant gene programs

To characterize the molecular logic of motor neuron maturation following initial fate specification, we restricted downstream analysis to the 11,709 MN-annotated cells (both sMN and vMNs) and performed high-resolution temporal transcriptomic analysis from day 15 through day 50. The top marker genes of each timepoint, displayed in temporal order, revealed a wave-like architecture of gene activation, in which successive cohorts of genes were sequentially recruited across the maturation timeline, reflecting a layered and temporally ordered progression from nascent neuronal identity toward functional specialization (**Fig. 3A**).

**Figure 3.**
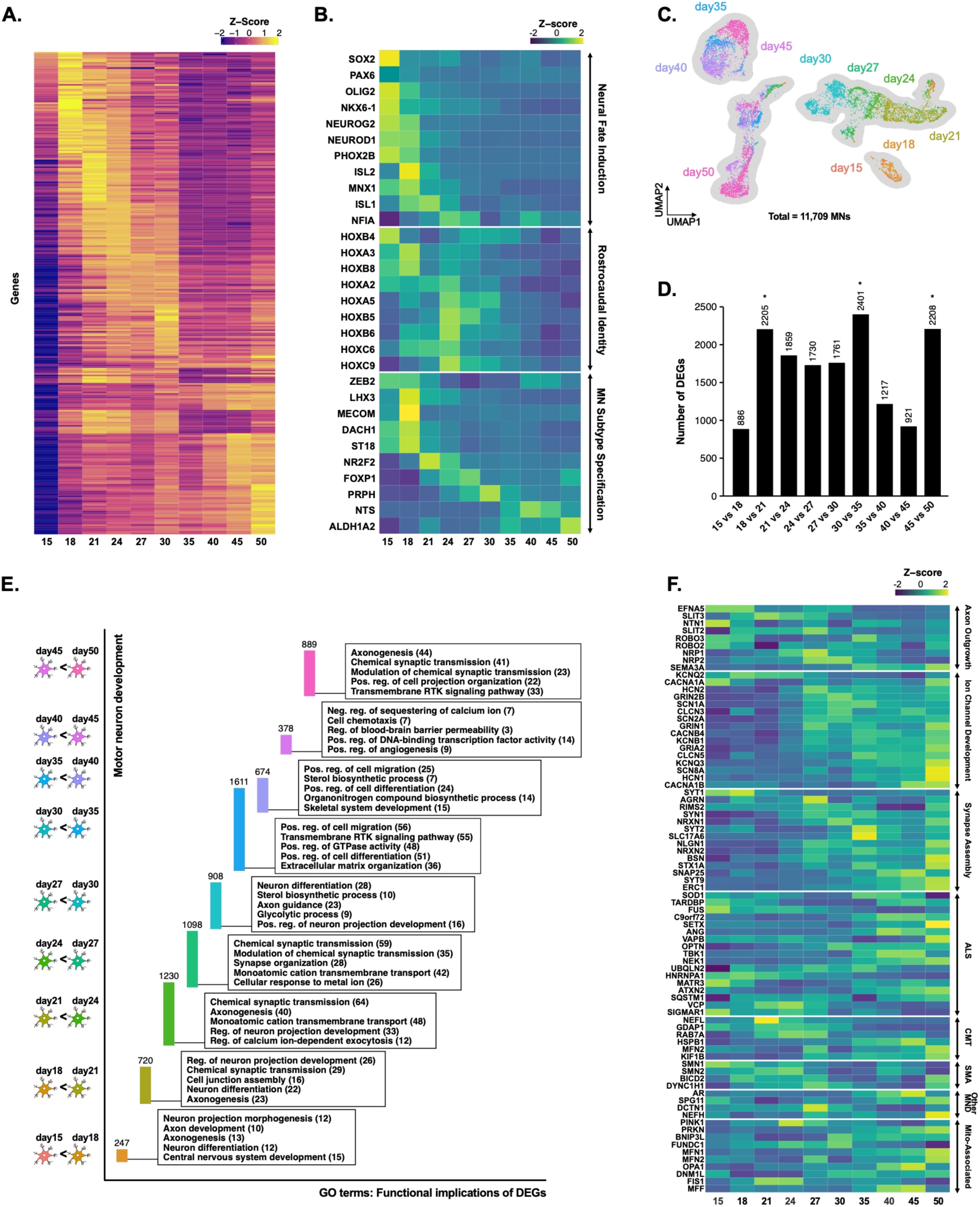
Transcriptional dynamics of motor neuron fate determination, rostro-caudal patterning, and functional maturation along the iPSC-MN differentiation trajectory. (A) Heatmap of the top 30 marker genes per time point (day 15-50). Rows, individual genes; columns, collection time points. (B) Curated heatmap of 30 genes in three categories: Neural Fate Induction (progenitor-to-postmitotic MN transcription factors), Rostro-caudal Identity (HOX genes), and MN Subtype Specification (medial motor column, LHX3; lateral motor column, FOXP1 and ALDH1A2; visceral MN, NTS). Genes are ordered within each category by peak expression timing. (C) UMAP projection of 11,709 motor neurons re-embedded from the full dataset, colored by collection time point. (D) Number of DEGs between consecutive time point pairs (Wilcoxon rank-sum test; adjusted p ≤ 0.05, |log2 fold-change| ≥ 0.4). Star symbols mark the three intervals with the highest DEG counts. (E) Gene Ontology biological process enrichment (Enrichr, GO BP 2023) for genes upregulated at each consecutive comparison; the five most significant terms per transition are shown (selection rule in Methods). Bar length, number of upregulated DEGs; parentheses, number of genes per term. Nominal P < 0.05 but FDR ≥ 0.05: skeletal system development (day 35-40); regulation of blood-brain barrier permeability, positive regulation of DNA-binding transcription factor activity and positive regulation of angiogenesis (day 40-45). RTK, receptor tyrosine kinase. (F) Curated heatmap of 80 functionally- and disease-relevant genes in eight categories: Axon Outgrowth, Ion Channel Development, Synapse Assembly, ALS, CMT, SMA, Other MND, and Mito-Associated. MFN2 appears in both CMT and Mito-Associated, reflecting its dual role as the CMT2A disease gene and a mitochondrial fusion factor. In all heatmaps, expression is Z-score normalized independently for each gene across the ten time points; color reflects each gene’s relative temporal profile and is not comparable between rows. Genes with a maximum timepoint mean expression below 0.05 were excluded from (B) and (F).

Focused profiling of curated transcription factor and identity marker dynamics resolved three regulatory modules with distinct temporal signatures (**Fig. 3B**). Neural fate induction factors, including SOX2, PAX6, and OLIG2, were rapidly silenced by day 21. Pan-MN determinants ISL1, ISL2, and MNX1 peaked sharply between day 18 and day 21 before declining by day 24-27, marking a transient early induction window that preceded subtype divergence rather than a sustained mid-maturation state. The rostrocaudal HOX code was confined to an early window and showed a broadly anterior-to-posterior temporal order within it: the most anterior paralogs peaked first (HOXB4 at day 15; HOXA3 and HOXB8 at day 18), followed by a coordinated cervical-to-thoracic cohort (HOXA2, HOXA5, HOXB5, HOXB6, HOXC6, HOXC9) that peaked together at day 24. All HOX genes declined below their time-course averages by day 30 and remained low thereafter, indicating that positional identity is established during the first two weeks of differentiation and subsequently fixed rather than progressively caudalized. Notably, the code terminated at thoracic-level paralogs: lumbar-level HOX genes (HOXA10, HOXC10, HOXD10, HOXD11) were not detected above background at any timepoint, indicating that this protocol generates motor neurons of cervical-to-thoracic, but not lumbar, positional identity. Within the MN subtype specification module, LHX3 defined medial motor column identity at an early stage (peak day 18), while ALDH1A2 accumulated toward a late maximum at day 50, marking a progressive shift toward lateral motor column character; FOXP1 showed a related but non-monotonic trajectory, peaking transiently at day 24-27 before a secondary rise at day 50. NTS, a visceral motor neuron marker, showed a distinct late induction, rising sharply after day 30 and peaking at day 40, consistent with the emergence of a visceral motor neuron-associated transcriptional state at this stage. PRPH peaked transiently at day 27-30, consistent with a discrete window of peripheral axon identity acquisition rather than a signal that intensified through late maturation. Projection of MN transcriptomes onto a dedicated UMAP embedding revealed a staged developmental trajectory punctuated by discrete spatial transitions (**Fig. 3C**). Consecutive DEG analysis between adjacent timepoints quantified the transcriptional dynamics underlying these shifts: DEG counts were highest at the day 18-21 (2,205), day 30-35 (2,401), and day 45-50 (2,208) transitions, with sustained high turnover between day 21 and day 30 (1,730-1,859 DEGs) (Fig. 3D). The day 18-21 and day 30-35 transitions coincided with discernible spatial displacements on the UMAP, consistent with global shifts in transcriptional identity accompanying early circuit elaboration and mid-stage synaptic maturation. The day 45-50 transition, by contrast, occurred without further spatial relocation, indicating that this late-stage transcriptional reorganization represents intensive molecular refinement within a stable cellular identity rather than a transition to a new transcriptional state.

GO-term enrichment analysis of genes upregulated at each consecutive transition revealed a temporally ordered succession of biological programs (**Fig. 3E**). Between day 15 and day 21, the dominant programs were axon guidance, axonogenesis, and synapse organization, consistent with structural elaboration of nascent motor axons and the initial scaffolding of synaptic connectivity. From day 21 through day 27, enrichment shifted toward chemical synaptic transmission and regulation of calcium ion-dependent exocytosis, marking the onset of synaptic release machinery. The day 27-30 transition was marked by a second wave of axonogenesis together with sterol biosynthesis and glycolysis, suggesting coupled structural and metabolic expansion. The day 30-35 transition was dominated by cell migration, receptor tyrosine kinase signaling, GTPase activity, and ECM organization. The day 35-40 and day 40-45 intervals yielded few terms reaching FDR < 0.05, indicating a plateau in program recruitment during this window. At the terminal day 45-50 transition, axon guidance re-emerged together with presynapse assembly, indicating that axonal and synaptic programs are re-engaged only at the end of the time course.

Gene-level inspection of functional and disease-associated modules resolved the temporal ordering of effector programs (**Fig. 3F**). Axon outgrowth and guidance genes were most active early, with six of nine peaking between day 15 and day 27 (EFNA5, NTN1, and ROBO2 at day 15; SLIT3 at day 21; SLIT2 and NRP1 at day 27), although a minority peaked later (NRP2 at day 30, ROBO3 at day 35, SEMA3A at day 50). Ion channel and synapse assembly modules were instead late-dominant and rose in parallel rather than sequentially: 13 of 16 ion channel genes and 12 of 14 synapse assembly genes peaked at day 30 or later, with eight and six of them respectively reaching their maximum at day 50. The ion channel module showed a particularly coordinated onset, with eight of its genes first exceeding their time-course average at day 27, coinciding with the emergence of synaptic transmission programs in Fig. 3E. Disease-associated modules showed gene-specific rather than category-wide temporal profiles. Within the ALS gene set, FUS, SIGMAR1, MATR3, TARDBP, and HNRNPA1 were maximally expressed at day 15-18 and declined thereafter, whereas C9orf72, TBK1, NEK1, ATXN2, ANG, and SETX remained below their time-course averages until day 35 or later and peaked between day 40 and day 50; SOD1 peaked at day 35, intermediate between these two groups. The CMT gene set divided evenly: NEFL, GDAP1, and RAB7A peaked at day 21-24 and declined thereafter, while HSPB1, MFN2, and KIF1B rose during late maturation and peaked at day 45-50. Among SMA-associated genes, SMN1 and SMN2 peaked early (day 15 and day 24) and showed no late induction, whereas the dynein-pathway genes BICD2 and DYNC1H1 followed irregular, bimodal trajectories with substantial late-stage expression. Other MND-associated genes were predominantly late (AR at day 45; SPG11 and NEFH at day 50), with DCTN1 the exception (day 27). Within the mitochondrial module, the fusion machinery was uniformly late (MFN1 and MFN2 at day 50; OPA1 at day 45), whereas fission and mitophagy components split across early and late windows (FIS1 at day 21 and PINK1 at day 24 versus MFF at day 45 and DNM1L at day 50). These patterns indicate that the transcriptional context in which disease-associated programs are normally expressed is established gene by gene rather than by disease category, and is only partially in place in early-stage iPSC-MNs.

### 2.4 Transcriptomic benchmarking reveals an embryonic identity in iPSC-derived motor neurons and module-specific gaps in fetal maturation

To characterize the degree of concurrence in the transcriptomic profiles of differentiating iPSC-MNs and native human spinal motor neurons, we integrated our longitudinal in vitro dataset with two complementary in vivo reference atlases: the Rayon et al.^41^ embryonic motor neuron dataset, which spans Carnegie stage 12 (post-conception day 26) through Carnegie stage 19 (post-conception day 47), and a human motor neuron dataset profiled in house for this study by our team at the University of Washington’s Neuromuscular Disease Research Group (UW NDRG) from spinal cord tissue provided by the UW Birth Defects Research Laboratory (BDRL), spanning late embryonic to fetal stages (post-conception day 49 through 88) (**Fig. 4A, 4B)**. The combined in vivo reference atlas comprised 4,792 motor neurons covering 62 days of human spinal cord development, integrated into a unified embedding using scVI/scANVI **(Fig. S6A, S6B)**. Within this reference atlas, pan-MN identity markers ISL1 and MNX1, cholinergic markers SLC5A7 and SLC18A3, and the axonal growth factor SLIT3 were broadly expressed, while maturation markers NEFM and NEFL accumulated progressively across fetal stages, and specification markers FOXP1 and HOXB2 resolved the expected columnar subpopulation structure **(Fig. S6C)**. Temporal dynamics of curated marker categories confirmed that specification genes including ST18, DACH1, MDK, and HOXB2 were enriched at early embryonic stages and declined thereafter, while transmission and excitability genes, including SLC18A3, HCN1, and RYR2, progressively accumulated through fetal development, validating the quality and consistent developmental progression of the in vivo reference atlas **(Fig. S6D)**.

**Figure 4.**
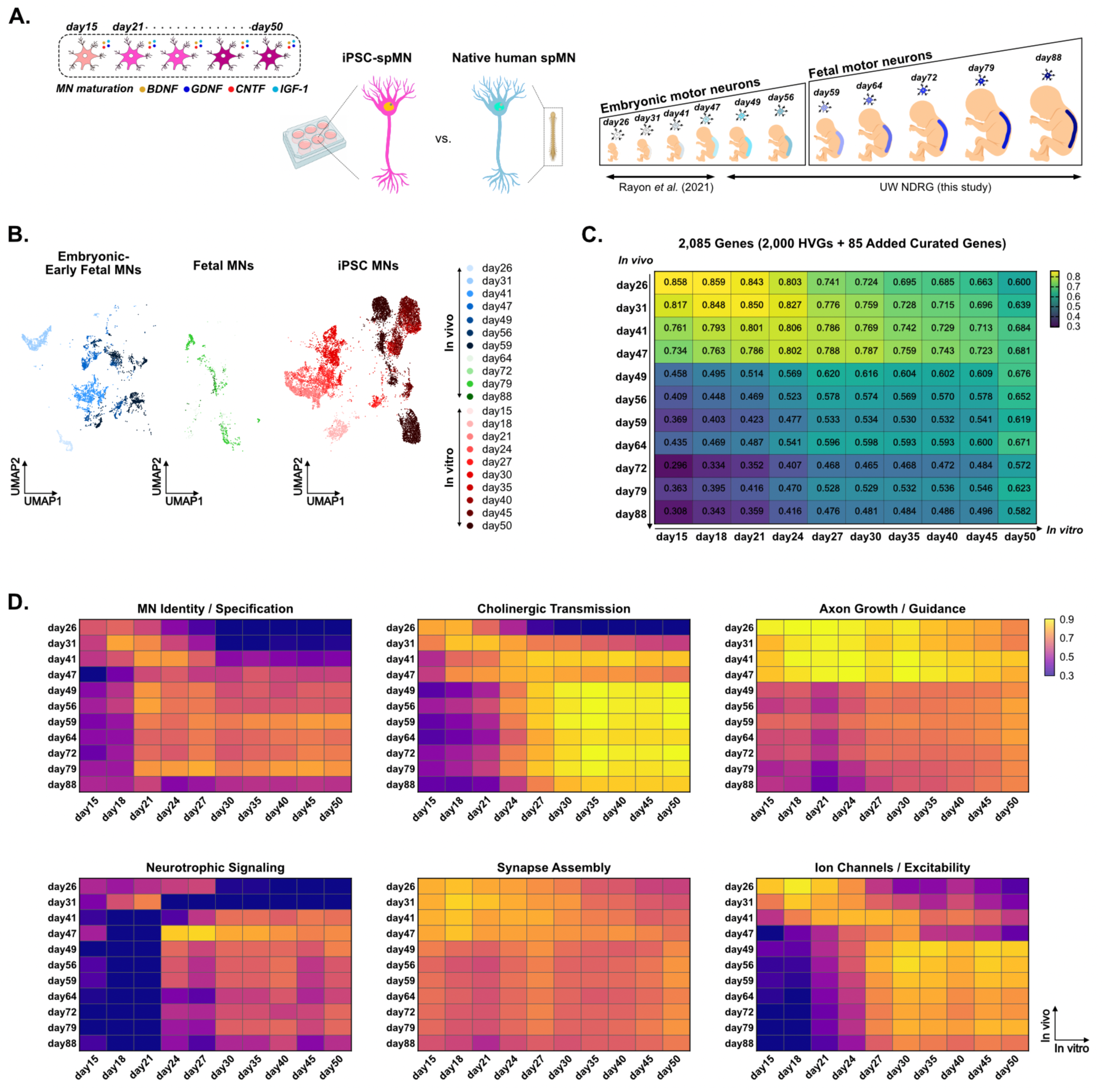
Transcriptomic similarity between iPSC-derived spinal motor neurons and in vivo human motor neurons across developmental stages (A) Schematic of the comparative analysis. iPSC-MNs (day 15-50) cultured with neurotrophic factors (BDNF, GDNF, CNTF, IGF-1) after fate determination are compared against two in vivo reference datasets: embryonic motor neurons (day 26-47) from Rayon et al.^41^, and embryonic and fetal motor neurons (day 49-88) profiled in this study by the UW Neuromuscular Disease Research Group (NDRG) from tissue provided by the UW Birth Defects Research Laboratory (BDRL). (B) Separate UMAP projections of in vivo MNs grouped by sampling window for visualization (embryonic to early fetal, day 26-59; fetal, day 64-88) and iPSC-MNs, each colored by collection time point. The three sets were embedded independently to preserve within-group transcriptional structure. (C) Pairwise Spearman correlation matrix between all in vivo (y-axis; Embryonic/Fetal day 26-88) and in vitro (x-axis; day 15-50) datasets, computed on pseudobulk log-normalized expression of the top 2,000 highly variable genes and 85 curated functional genes (2,085 genes in total), providing a global transcriptomic similarity index across the full developmental spectrum. (D) Category-resolved pairwise Spearman correlation matrices computed for six functionally defined gene sets: MN identity and specification, cholinergic transmission, axon growth and guidance, neurotrophic signaling, synapse assembly, and ion channels and excitability, with the same axes as (C). (C) uses an independent color scale. The six matrices in (D) share one color scale clipped at 0.3 and 0.9; values outside this range (including negative values in neurotrophic signaling) are shown in the end colors. Numbers of genes per module: MN identity and specification, n = 23; cholinergic transmission, n = 18; axon growth and guidance, n = 23; neurotrophic signaling, n = 9; synapse assembly, n = 23; ion channels and excitability, n = 23 (gene lists in Table S1). Module gene sets were curated by function and are not mutually exclusive; six genes (CHAT, SLC5A7, SNAP25, STX1A, SYT1, RIMS2) appear in both the cholinergic transmission and synapse assembly sets. With n=9, neurotrophic signaling correlations take discrete values (steps of 1/60), and identical gene rank orders give identical values for in vivo day 56 and day 59 and for in vitro day 30 and day 35.

Pairwise transcriptomic correlation between all in vitro and in vivo timepoints, computed across the 2,000 most highly variable genes and 85 curated functional genes, revealed a systematic stage-matched correspondence (**Fig. 4C**). The highest global correlation (ρ = 0.859) was observed between in vivo day 26 embryonic MNs and in vitro day 15-18, confirming that our earliest post-specification iPSC-MNs most closely resemble the transcriptomes of early embryonic human MN. Correlation values declined progressively with advancing in vivo age: early embryonic stages (day 26-47) paired best with early in vitro timepoints (day 18-24), while the later fetal stages (day 64-88) showed substantially reduced correlations across all in vitro stages. Even the latest in vitro timepoint (day 50) reached a maximum global correlation of only ρ = 0.671 with the fetal stage (day 64), demonstrating that prolonged in vitro culture does not fully bridge the transcriptional distance to late fetal motor neuron identity.

Category-specific correlation analysis across six functionally defined gene modules established that this global maturation gap is not uniformly distributed across biological programs (**Fig. 4D; Table S1)**. MN identity and specification genes reached the lowest maximum correlation of the six modules (ρ = 0.787). The earliest embryonic stages correlated moderately with the youngest cultures (in vivo day 31 versus in vitro day 18, ρ = 0.775) but fell to near zero against in vitro day 30 and later (ρ = 0.10-0.32 for in vivo days 26 and 31), whereas from in vivo day 41 onward each stage varied by only ρ = 0.13-0.35 across the full in vitro series (maximum ρ = 0.787), with the best-matching in vitro timepoint scattered between day 21 and day 45 rather than advancing with in vivo age. The embryonic motor neuron identity signature is therefore matched best by the youngest cultures, and resemblance to this embryonic reference declines as differentiation proceeds, as expected for a transient specification program rather than a sustained one. Cholinergic transmission genes were the only module to maintain high correlations with fetal stages (ρ = 0.84-0.90 for in vivo days 64-88), whereas every other module fell below ρ = 0.81 for these late-stage comparisons. While the best-matching in vitro timepoint for the earliest in vivo embryonic stages was day 18 (ρ = 0.80-0.82), the best timepoint for matching to in vivo fetal stages was in vitro day 30-35, indicating that in vitro maturation tracks the in vivo cholinergic trajectory, although the match plateaus from in vivo day 49 onward rather than advancing continuously. Axon growth and guidance genes showed high correlations at embryonic in vivo stages, but these values declined progressively as in vivo development advanced, suggesting that the later phases of axonal maturation are not fully recapitulated in vitro. Neurotrophic signaling spanned the widest range of any module (ρ = −0.10 to 0.85), but its structure was coarse rather than graded: in vivo stages from day 41 onward correlated poorly with in vitro day 18-21 (ρ = −0.10 to 0.22) and moderately with day 24 and later (ρ = 0.38-0.85), while the two earliest embryonic stages showed the opposite arrangement. With only nine genes, this module carries the weakest statistical support of the six and is reported here as a qualitative observation. Synapse assembly correlations spanned the narrowest range of the six modules (ρ = 0.54-0.85). The best-matching in vitro timepoint shifted from day 18 for embryonic stages to day 50 for fetal stages, the direction expected for progressive maturation, but even at the latest culture timepoint correlations with fetal stages reached only ρ = 0.70-0.75, well below the ρ = 0.84-0.90 reached by the cholinergic transmission module. Ion channel and excitability genes showed a distinct block structure in which early in vivo stages (day 26-31) paired with early in vitro timepoints (day 15-24) yielded high correlations (up to 0.88), whereas middle-to-late in vivo stages (day 47 onward) paired with the earliest in vitro timepoints (day 15-18) showed markedly low correlations (0.24-0.43). From in vitro day 35 onward, the best-matching in vivo stage shifted to fetal day 49, but correlations with fetal stages (day 49-88) peaked at in vitro day 30-35 and remained moderate (up to 0.86) relative to those observed for cholinergic transmission.

GO-term analysis of consecutive in vivo transitions confirmed that the sequential logic of functional program recruitment is broadly conserved between in vitro and in vivo development. Chemical synaptic transmission was enriched from the earliest transition (CS12 to CS14) and peaked at CS14 to CS17, together with axon guidance, which remained enriched through the CS19-to-day 49 transition; later fetal transitions added regulatory synaptic programs, such as regulation of glutamatergic synaptic transmission (day 79 to day 88). Axonal and synaptic programs are thus recruited together from embryonic stages, with synaptic regulation added late, paralleling iPSC-MNs, in which synaptic transmission programs appear from day 18 to day 21 (**Fig. 3E) (Fig. S6D, S6E)**.

### 2.5 Temporal concordance analysis reveals module-specific fidelity of gene expression dynamics between iPSC-MN differentiation and native human spinal motor neuron development

Pairwise transcriptomic correlations, including module-resolved analyses, establish which in vivo developmental stages iPSC-MNs most closely resemble at any given timepoint. However, they do not reveal whether individual genes within each module are recruited in the same sequential order in vitro as in vivo; a distinct question about the internal temporal logic of each program rather than its overall expression level (**Fig. 5A**). To estimate temporal concordance, we ranked genes within each functional module **(Table S1)** by the timepoint of peak expression separately in vivo and in vitro and compared the paired rankings for each gene. We then computed Spearman rank correlations (ρ) between in vivo and in vitro peak ranks to summarize concordance for each module, with higher ρ indicating that the relative order of peak expression is better preserved between systems.

**Figure 5.**
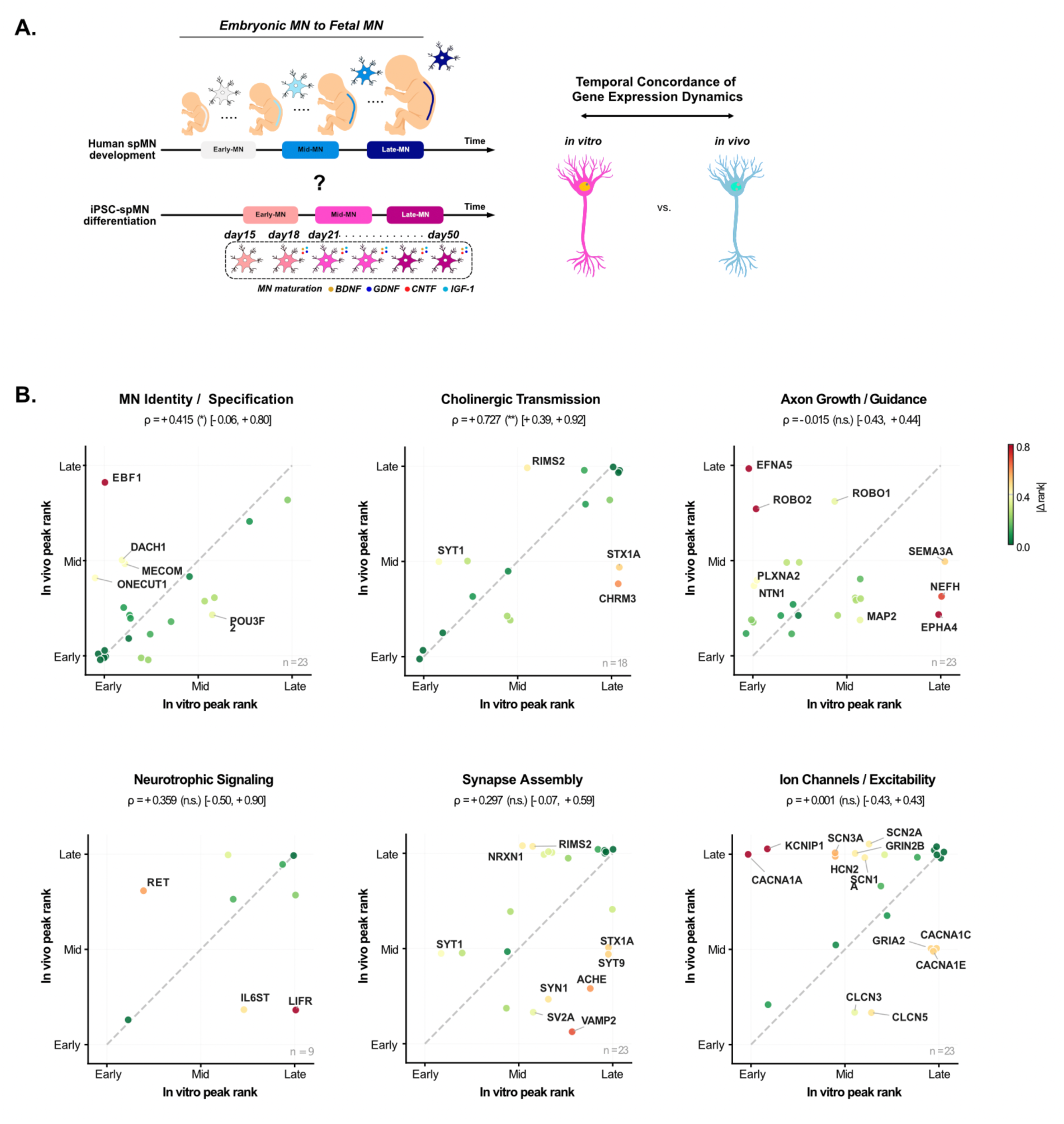
Temporal concordance of gene expression dynamics between iPSC-derived spinal motor neurons and in vivo human motor neurons across functional gene modules (A) Schematic of the developmental dynamics comparison. Human spinal MN development proceeds from embryonic to fetal stages in vivo, while iPSC-MN differentiation spans day 15 to day 50 in vitro in the presence of neurotrophic factors (BDNF, GDNF, CNTF, IGF-1). Rather than comparing absolute expression levels at matched timepoints, this analysis asks whether the relative temporal order of peak gene expression is preserved between the two systems. (B) Temporal concordance of peak expression timing for genes within six functionally defined modules. For each gene, the timepoint of maximal pseudobulk log-normalized expression was converted to a normalized position within its time course (0, earliest timepoint; 1, latest timepoint; axis labels Early, Mid, and Late), and in vitro (x-axis) and in vivo (y-axis) peak positions are plotted against each other. Each dot represents one gene, with small random jitter added to reduce overlap; representative genes are labeled. Dot color encodes the absolute difference between in vitro and in vivo peak positions (|Δ rank|), from green (concordant) to red (discordant). The dashed diagonal indicates identical relative timing in both systems. Each panel reports the Spearman rank correlation coefficient (ρ), its significance, and its two-sided 95% bootstrap confidence interval (1,000 gene resamplings); n, number of genes per module (gene lists in Table S1). Significance was assessed by a one-sided permutation test (H1: ρ > 0; 1,000 permutations) without correction for multiple comparisons: n.s., not significant; *, p < 0.05; **, p < 0.01.

Temporal concordance was strongest for cholinergic transmission genes (ρ = +0.727, p < 0.01, 95% CI [+0.39, +0.92], n = 18), indicating that the sequential order of cholinergic gene induction is robustly recapitulated in vitro (**Fig. 5B**). MN identity and specification genes showed modest concordance (ρ = +0.415, one-sided permutation p < 0.05; two-sided bootstrap 95% CI [−0.06, +0.80]; n = 23), though notable outliers such as POU3F2, which peaked early in vivo but was shifted toward later in vitro timepoints, suggest that a subset of specification factors are subject to in vitro-specific regulatory timing. Synapse assembly genes exhibited a non-significant positive trend (ρ = +0.297, n.s., n = 23), with earlier-peaking components temporally shifted relative to their in vivo counterparts.

In contrast, axon growth and guidance genes showed no temporal concordance (ρ = −0.015, n.s., n = 23), with rank correlations indistinguishable from zero. Several guidance molecules that peak late in vivo were among the earliest induced in vitro, while others showed the reverse pattern, consistent with a broad reorganization of the in vitro axon growth and guidance program relative to native development. Ion channel and excitability genes were equally discordant (ρ = +0.001, n.s., n = 23), with extensive scatter across the concordance space and an apparent temporal compression of the in vitro ion channel and excitability program relative to in vivo. Neurotrophic signaling showed a non-significant positive trend (ρ = +0.359, n.s., n = 9), with the small module size precluding definitive conclusions.

Together, these results establish a hierarchy of temporal fidelity across functional modules: cholinergic transmission programs are temporally concordant with in vivo development, MN identity and specification genes are partially concordant, and the modules for axon growth and guidance and for ion channels and excitability show no significant temporal correspondence. These findings define the boundaries of in vitro developmental fidelity and identify specific gene programs as targets for future protocol refinement. Because p-values were not corrected for multiple comparisons across the six modules, significance designations should be interpreted alongside the reported effect sizes and bootstrap confidence intervals.

### 2.6 Skeletal muscle-conditioned medium remodels extracellular matrix and cholesterol-synthesis programs and enhances network activity without advancing synaptic or ion-channel programs

Given the developmental gap between iPSC-MNs and fetal human motor neurons identified above, we drew on a well-established feature of normal motor neuron biology: skeletal muscle is a major source of the secreted trophic factors that support motor neuron survival and maturation. Although our iPSC-MN cultures are already supplemented with a defined set of recombinant neurotrophic factors, we reasoned that this cocktail likely represents an incomplete substitute for the full muscle-derived secretome. We therefore asked whether factors present in skeletal muscle-conditioned medium could advance the programs that lagged behind in vivo development. Human fetal skeletal myoblasts isolated from post-conception day 94 lower limb tissue (PCD94) were confirmed for myogenic identity by immunostaining and contractile capacity by longitudinal force measurements in 3D muscle tissue constructs, with peak force stabilizing at approximately 1,400-1,500 µN from day 14 onward **(Fig. S7)**. Skeletal muscle conditioned medium (SkMCM) was generated by conditioning differentiated myotube cultures in serum-free medium and applied to iPSC-MNs from day 18, for 6 days prior to transcriptomic profiling and continuously until day 40 for electrophysiological recording, and its protein composition was characterized by mass spectrometry (**Fig. 6A; Fig. S8)**. Immunofluorescence for HB9 and VAChT confirmed that SkMCM-treated iPSC-MNs retained motor neuron identity (**Fig. 6B**).

**Figure 6.**
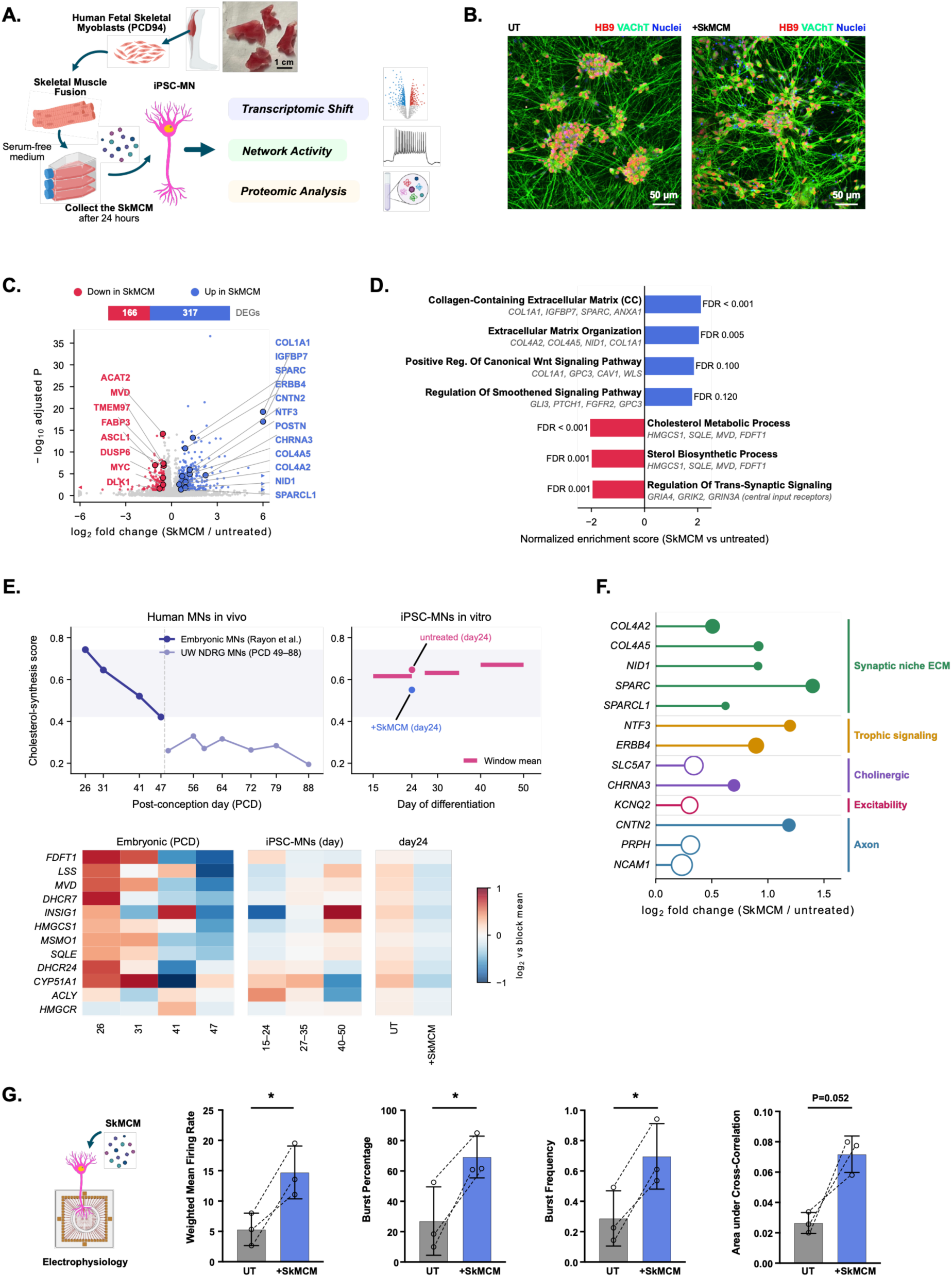
Skeletal muscle-conditioned medium remodels extracellular matrix and cholesterol-synthesis programs and enhances spontaneous electrophysiological activity of iPSC-derived spinal motor neurons (A) Schematic of the experimental paradigm. Human fetal skeletal myoblasts (post-conception day (PCD) 94, passage 0) were differentiated into myotubes, and the medium was conditioned under serum-free conditions for 24 hours and applied to iPSC-MNs (SkMCM). Effects were assessed across transcriptomic, functional, and proteomic readouts. (B) Representative immunofluorescence images of iPSC-MNs under untreated (UT) and SkMCM-treated (+SkMCM) conditions, stained for HB9 (red), VAChT (green), and nuclei (blue). Scale bars, 50 μm. (C) Volcano plot of SkMCM-treated versus untreated MNs (Wilcoxon rank-sum test; DEG, adjusted p < 0.05 and |log2FC| ≥ 0.5 with the same direction in both replicates; 166 down, red; 317 up, blue). Labeled up-regulated genes include ECM, trophic and cholinergic genes; labeled down-regulated genes include sterol-metabolism and progenitor-associated genes. Genes beyond the x-axis range are drawn at the edge (arrowheads). (D) Preranked gene set enrichment analysis (GSEA; GO Biological Process and Cellular Component 2023, CC terms marked) of all genes detected in >5% of cells. Bars, normalized enrichment score; selected terms with FDR < 0.25 representing the main up- and down-regulated programs are shown with representative leading-edge genes (full results can be regenerated with the code in the repository). **(E)** Cholesterol-synthesis score (mean log-normalized expression of the 12 leading-edge genes of “cholesterol metabolic process” in D). Top left, human MNs in vivo: embryonic MNs (Rayon et al.,^41^ PCD 26-47) and UW NDRG MNs (PCD 49-88; single-nucleus, so absolute levels are not directly comparable to whole-cell data); dashed line, change of dataset. Top right, iPSC-MNs: bars, means of untreated days 15-24, 27-35 and 40-50; magenta dot, untreated day 24; blue dot, day 24 after SkMCM treatment (untreated value scaled by the SkMCM/untreated ratio, −15%). Shaded band, embryonic range. Bottom, expression of the 12 genes in embryonic MNs, untreated iPSC-MNs and day-24 untreated (UT) versus SkMCM-treated MNs (log2 relative to the mean of each block). **(F)** Selected up-regulated genes grouped by function. Bars, log2FC (SkMCM/untreated); filled circles, DEGs; open circles, adjusted p < 0.05 below the fold-change cut-off; circle size, fraction of SkMCM-treated cells expressing the gene. **(G)**Multi-electrode array (MEA) recordings at day 40 comparing spontaneous network activity between UT and +SkMCM iPSC-MNs (both in the presence of Compound E). SkMCM increased weighted mean firing rate, burst percentage, and burst frequency (*, p < 0.05; paired t-test, two-tailed, on differentiation means), with a trend toward increased network synchrony (area under normalized cross-correlation, P = 0.052). Bar graphs show mean ± SEM with differentiation means connected by dashed lines (n = 3 independent differentiations; 20 wells per condition in total).

Single-cell transcriptomic profiling of SkMCM-treated versus untreated iPSC-MNs (both at day 24 post-induction from iPSCs, 6 days in SkMCM) identified 483 significantly differentially expressed genes (|log2FC| ≥ 0.5, adjusted p < 0.05, same direction in both replicates), comprising 166 downregulated and 317 upregulated genes (**Fig. 6C**). Upregulated genes were dominated by extracellular matrix (ECM) and TGF-β pathway genes (e.g., COL1A1, COL4A2, NID1, POSTN, IGFBP7, TGFBR2), together with the trophic factor NTF3 and the neuregulin receptor ERBB4 (**Fig. 6C, 6F)**. Fibroblast markers (COL3A1, DCN) remained essentially undetected, whereas neuronal markers (STMN2, NEFM) were expressed in ∼99% of cells, indicating that the ECM signature arose within neurons rather than from contaminating cells. Downregulated genes included sterol-metabolism genes (MVD, ACAT2, TMEM97, FABP3) and progenitor-associated or FGF-target genes (ASCL1, DLK1, MYC, DUSP6). Preranked gene set enrichment analysis identified ECM organization as the top upregulated program (NES 2.05, FDR 0.005) and cholesterol metabolic process as the most depleted (NES −2.05, FDR < 0.001); regulation of trans-synaptic signaling, largely reflecting receptors for central synaptic inputs, was also reduced (**Fig. 6D**).

Cholesterol synthesis is developmentally regulated in vivo: a score built from the 12 leading-edge genes of this program declined steadily across embryonic motor neuron development (PCD 26-47; **Fig. 6E**). Untreated iPSC-MNs remained at early embryonic levels (comparable to PCD 26-31) without declining between day 15 and day 50, and SkMCM lowered the day-24 score by 15%, shifting it toward later embryonic levels (**Fig. 6E**). All 12 genes changed in the direction of later-stage motor neurons (PCD 49-88), and 11 of 12 toward late embryonic (PCD 41-47) motor neurons. By comparison, most presynaptic and axonal genes were not differentially expressed (33 of 35 expressed genes), and module-level similarity to the in vivo references was not measurably increased. SkMCM therefore preferentially remodeled ECM and sterol-metabolic programs, whereas the synaptic and ion-channel programs that lag behind in vivo development were not detectably advanced within the 6-day treatment window. SkMCM therefore selectively remodeled ECM and sterol-metabolic programs but was not sufficient to advance the synaptic and ion-channel programs that lag behind in vivo development.

To test whether these transcriptional changes were accompanied by a functional phenotype, we recorded spontaneous network activity on MEAs at day 40, after continuous SkMCM treatment from day 18, in paired cultures from three independent differentiations (20 wells per condition in total; both conditions in the presence of Compound E; **Fig. 6A, 6G**). SkMCM significantly increased weighted mean firing rate (5.3 vs. 14.7 Hz, ∼2.8-fold, p = 0.036), burst percentage (27% vs. 69%, p = 0.016), and burst frequency (0.29 vs. 0.70 Hz, ∼2.4-fold, p = 0.014), with a trend toward higher network synchrony (normalized cross-correlation area, 0.027 vs. 0.072, p = 0.052) (Fig. 6G). All four measures changed in the same direction in each of the three differentiations. The number of active electrodes was similar between conditions (15.0 vs. 15.9 of 16), indicating that the increase reflected higher activity per recording site rather than broader electrode coverage. The increase in burst percentage was particularly informative: in SkMCM-treated cultures, about two-thirds of spikes occurred within bursts, compared with about one quarter in untreated cultures, indicating that SkMCM reorganized spontaneous activity into coordinated bursting rather than simply raising the firing rate.

Because these network-level changes occurred without corresponding changes in ion-channel or synaptic transcripts, they are more consistent with altered connectivity or extracellular substrate than with increased intrinsic excitability. Basement-membrane components induced in motor neurons (COL4A2, NID1) and present in SkMCM **(Fig. S8)** could support neurite growth and synapse formation, and exogenous lipoprotein-derived cholesterol is known to promote synaptogenesis in cultured neurons^43^. Because transcriptomes were profiled at day 24 and network activity at day 40, later transcriptional changes in synaptic programs cannot be excluded. Mass spectrometry of SkMCM from three independent conditioned-medium batches quantified 682 proteins **(Fig. S8)**. Of the 111 proteins more abundant than in unconditioned medium in all batches and the 438 detected only in SkMCM, 105 were annotated as secreted **(Fig. S8A)**. These were dominated by ECM and basement-membrane components, including collagen IV, nidogens, laminins, and perlecan (HSPG2), and ECM organization was the most enriched biological process (FDR 5 × 10⁻¹⁴; **Fig. S8A, S8B**). This enrichment did not depend on the secretion annotation: the 111 enriched proteins alone also yielded ECM organization (FDR 0.028). SkMCM also contained the lipoproteins APOE and APOA1, a potential exogenous source of cholesterol consistent with the reduced cholesterol-synthesis program in treated motor neurons (**Fig. S8A**). Plasma proteins (e.g., hemopexin, haptoglobin) were detected despite three PBS washes, indicating carry-over from the serum-containing growth medium. Together, these results link the ECM and cholesterol responses of iPSC-MNs to components present in SkMCM, while the factors acting on synaptic and ion-channel programs, if any, remain to be identified **(Fig. S8C)**.

## 3. Discussion

### 3.1 Temporally ordered transcriptional transitions shape iPSC-derived motor neuron development and define gene-specific constraints for disease modeling applications

Our longitudinal atlas reveals that motor neuron maturation following fate-decision advances through temporally ordered transcriptional transitions, with the largest changes at day 18-21, day 30-35, and day 45-50. This architecture challenges the common practice of treating culture time as a linear proxy for maturity, and echoes findings in murine motor neuron development, where transcriptional dynamics likewise proceed through discrete developmental windows rather than gradually, with over 40% of expressed genes differentially regulated across the E10.5-E13.5 and E13.5-P4 transitions before stabilizing almost completely thereafter, with under 1% of genes changing between P21 and P56.^44^ Programs progressed from axon guidance and synapse organization to synaptic transmission, plateaued between day 35 and day 45, and re-engaged axonal and synaptic programs at day 45-50. This ordering is consistent with the downregulation of axon-guidance programs alongside a concurrent, sustained rise in synaptic gene expression reported during murine motor neuron maturation in vivo, and with the sequential induction of axon-guidance genes (DCC, SLIT1/2, NTNG1) during early progenitor-to-motor-neuron conversion followed by later upregulation of cholinergic synapse genes (ChAT, AChE) in human iPSC-derived motor neuron differentiation^45^, indicating that this axon-guidance-to-synapse sequence, though not necessarily its precise timing, is conserved across species and differentiation systems. The day 45-50 transition is notable for producing extensive transcriptional remodeling without spatial displacement on the UMAP, indicating refinement within a committed identity rather than a cell state transition; to our knowledge, this specific mode of late-stage molecular refinement, extensive transcriptional change occurring within an already-committed cellular identity, has not been directly characterized in prior motor neuron maturation datasets.

Building on this staged architecture, analysis of disease-relevant gene expression reveals that iPSC-MN immaturity in cell-based disease models is not a single global limitation, but a gene-specific constraint that varies even within a single disease category. Among ALS-associated genes, FUS and SIGMAR1 were maximally expressed at the earliest timepoint sampled (day 15) and declined thereafter, whereas C9orf72, the most common genetic cause of ALS, together with TBK1, NEK1, ATXN2, ANG, and SETX, remained below its time-course average until day 35 or later and reached maximal expression between day 40 and day 50. Models probing C9orf72-dependent phenotypes before this window may therefore lack the relevant transcriptional context, while FUS-dependent phenotypes face the opposite constraint. The CMT-associated gene set divided into two temporal groups: NEFL, GDAP1, and RAB7A peaked during the early axon-outgrowth window (day 21-27) and declined thereafter, whereas HSPB1, MFN2, and KIF1B rose during late maturation and reached their maxima at day 45-50. This division broadly tracks the distinction between components engaged during axon outgrowth and those associated with maintenance functions such as chaperone activity, mitochondrial fusion, and long-range axonal transport, and implies that no single culture age is optimal across CMT-associated genes. Among SMA-associated genes, SMN1 and SMN2 were maximally expressed early (day 15-24), supporting the use of early-stage cultures for SMN-centered phenotyping, whereas BICD2 and DYNC1H1, which cause SMA-like distal hereditary motor neuropathies through dynein-pathway dysfunction, showed irregular trajectories with substantial late-stage expression, indicating that the early-timepoint rationale does not extend to the dynein axis of SMA. A second constraint is positional rather than temporal: the HOX code in these cultures terminated at thoracic-level paralogs, with no lumbar-level HOX expression detected at any timepoint, so motor neuron pools of lumbar identity are not represented at any culture age. Taken together, these observations indicate that the experimental window in iPSC-MN disease models should be selected according to the specific gene or pathway under study rather than by disease category, and that the resulting constraints govern which motor neurons are modeled as well as when they are assayed.

### 3.2 iPSC-MNs closely model embryonic but not fetal motor neuron identity

Our pairwise correlation analysis places the earliest post-specification iPSC-MNs (day 15-18) at ρ = 0.859 with in vivo day 26 embryonic motor neurons, confirming that current small-molecule protocols such as ours faithfully capture the transcriptional state at the moment of human motor neuron birth. The more significant finding is the developmental ceiling: the latest in vitro timepoint (day 50) achieves a maximum global correlation of only ρ = 0.671 with the earliest fetal stage (day 64), a gap that reflects qualitatively distinct biology rather than elapsed time, given that in vivo motor neurons at day 64 have experienced synaptic target contact, spontaneous synaptic activity, and are embedded in a rich trophic and mechanical environment that is typically absent in vitro. Analysis of iPSC-MN transcriptome concordance with late in vivo stages only (day 49 onward) reveals that in vitro transcriptomic correspondence plateaus between in vitro day 27 and day 45, followed by an increase at day 50, the latest timepoint examined. However, even at this peak, correspondence with late in vivo reference datasets remains substantially lower than that observed between early matched timepoints (e.g., in vivo day 88 vs. in vitro day 50: ρ = 0.582, compared to ρ = 0.86 at the best early-stage pairings). This suggests that in vitro cultures fail to recapitulate the full extent of late fetal transcriptomic maturation, regardless of culture duration. Whether this pattern reflects a maturation plateau imposed by missing environmental cues, transcriptional drift accumulated through prolonged monolayer culture, or progressive stabilization into a state with no direct fetal in vivo counterpart cannot be resolved from correlation structure alone. Notably, the late stage increase in transcriptional concordance observed at day 50, and the absence of postnatal and adult motor neuron references from this dataset, leaves open the possibility that late iPSC-derived motor neurons are continuing to progress toward a post-fetal transcriptional identity that falls outside the comparison space defined here.

Two non-exclusive hypotheses account for this ceiling. 1) The environmental hypothesis holds that iPSC-MNs have intrinsic capacity to progress further but are constrained by the absence of inductive signals normally provided by glial, skeletal muscle, interneurons, or other supporting cell types. 2) The epigenetic barrier hypothesis, developed by Mertens and colleagues, holds that iPSC reprogramming resets aging-associated transcriptional signatures to an embryonic ground state, creating a chromatin-level ceiling that differentiation signals alone cannot overcome.^23,34,46,47^ As discussed below, our data are consistent with the environmental hypothesis but do not exclude a chromatin-level barrier.

### 3.3 Module-specific fidelity: cholinergic transmission as the most faithfully reproduced program

Global correlation coefficients conceal substantial heterogeneity across functional programs. Taken together, the pairwise correlation and temporal concordance analyses reveal a three-tier hierarchy. Sustained cell-autonomous programs (cholinergic transmission) are reproduced on both measures; transient cell-autonomous programs (MN identity and specification) are reproduced at the stage where they are active; and programs that depend on target contact or patterned activity (axon growth and guidance, synapse assembly, ion channels and excitability) fall away, most clearly for axon growth and guidance and synapse assembly, where the loss is evident in the pairwise correlations themselves. Cholinergic transmission genes occupy the apex of this hierarchy (ρ = +0.727, p < 0.01, n = 18). This module’s cholinergic-specific core, including CHAT, SLC18A3 and SLC5A7, is governed by a cell-autonomous regulatory cassette in which ISL1/2 and LHX3 directly activate transcription through well-characterized enhancer elements, independent of target contact or patterned activity, consistent with its faithful recapitulation in vitro. ^48–51^ The module also includes general presynaptic release components, whose induction is not accounted for by this cassette. The pairwise correlation data point the same way. Cholinergic transmission is the only module whose correlations are higher against the latest in vivo stages (day 64-88, ρ = 0.84-0.90) than against the earliest embryonic stages (day 26-47, ρ = 0.80-0.85); the global transcriptome, axon growth and guidance, synapse assembly, and neurotrophic signaling show the opposite ordering, and MN identity and ion channels are little changed across the two (**Fig. 4C, 4D)**. Maturation in these cultures is therefore program-selective rather than globally arrested: within fifty days the cholinergic program reaches a transcriptional state that resembles fetal motor neurons more closely than embryonic ones, while the transcriptome as a whole does not. Because the embryonic and fetal references were generated by different capture methods, the contribution of that difference to this ordering is addressed in the Limitations section of this manuscript. MN identity and specification genes show modest concordance (ρ = +0.415, one-sided permutation p < 0.05; two-sided bootstrap 95% CI [-0.06, +0.80]; n = 23), with notable outliers suggesting that a subset may face stochastic drift or respond to activity-dependent cues absent in vitro. The axon growth and guidance and the ion channel and excitability programs show temporal concordance indistinguishable from zero (ρ = −0.015 and +0.001, respectively). These are also the two modules with the flattest in vivo temporal profiles: in more than half of their genes the highest and second-highest in vivo timepoints differ by less than 10% of the expression range, and for ion channel genes 74% rise sharply at the embryonic-to-fetal dataset boundary, so peak assignment is least reliable precisely where concordance is lowest. Loss of concordance in these programs is therefore consistent with their known dependence on retrograde target-derived signals and activity-sculpted sequential induction,^52–55^ but cannot be separated from these measurement limitations. Their pairwise correlations are unaffected, since rank correlation within a timepoint pair is insensitive to an expression shift shared across the module (**Fig. 4D**).

This module-specific pattern is consistent with the environmental hypothesis outlined above, but it does not discriminate that hypothesis from a chromatin-based account, and we do not interpret it as doing so. The expectation that an intrinsic epigenetic barrier would impair maturation indiscriminately holds only if such a barrier is overcome uniformly across loci. Proneural factors including ASCL1, NEUROG2, and NEUROD1 act as pioneer factors that engage their target sites largely independently of the prior chromatin state and establish factor-specific accessibility landscapes that in turn shape downstream transcription factor binding^56–60^; a uniform barrier could therefore be breached selectively at pioneer-controlled loci while persisting elsewhere. Pioneer activity may further covary with cue-dependence, since fate-specification programs are characteristically pioneer-driven. Module specificity is thus an expected outcome under both models, and we treat the mechanism as unresolved.

What the analysis does establish is independent of that mechanism: it identifies which programs remain discordant with the in vivo reference at the end of the differentiation window, and this map is what constrains protocol design. Programs that have already converged, such as cholinergic gene expression, are unlikely to be limiting, whereas axon growth and guidance, synapse assembly, and ion channel and excitability programs will require qualitatively different interventions, including target-derived signals and patterned electrical stimulation. Resolving the underlying mechanism will require chromatin accessibility profiling at the discordant loci in late-stage iPSC-MNs, where loci that are accessible but untranscribed would exclude a chromatin barrier and closed loci would implicate one. Comparison with directly converted motor neurons, which preserve aging-associated chromatin states, offers a complementary but not independent test, since such conversions are themselves pioneer-factor driven, and is further constrained by limited scalability and reduced subtype specificity. A target-derived rescue experiment approaches the same question from the opposite direction. Full restoration of module-level correspondence with the in vivo reference would establish that the absence of extrinsic cues is sufficient to account for the incomplete maturation, although partial or absent restoration would remain compatible with either an intrinsic barrier or an incomplete cue set. The conditioned-medium experiment discussed below tests whether target-derived signals can advance these programs. Its design, a single treated timepoint rather than a treated time course, supports differential expression and network activity readouts but not a re-measurement of module-level correspondence across the differentiation window, and therefore does not establish sufficiency in the sense defined above. What combination of cues would be required to close the developmental gap, and whether soluble factors can contribute to it without physical target contact, patterned activity, or glial input, is considered in the Limitations section of this manuscript.

The module-resolved concordance map and the disease-gene timing described in Section 3.1 intersect in a way that directly constrains disease modeling. Disease-associated genes divide by the stage at which they are expressed in vitro, and the correct response is not simply to culture longer. Genes active in the early window, including FUS, SIGMAR1, SMN1 and SMN2, and the early CMT set NEFL, GDAP1 and RAB7A, peak at day 15-27, the interval in which these cultures match a defined human stage most closely (ρ = 0.859 against in vivo day 26). Genes requiring late expression, including C9orf72, TBK1, NEK1, SETX, HSPB1, MFN2 and KIF1B, reach their maxima at day 35-50. Late cultures are indeed the best available match for fetal stages, with day 50 the closest in vitro timepoint for every fetal reference sampled. The cost is that the best correlation achievable by any in vivo stage declines monotonically with culture age, from ρ = 0.859 at day 18 to ρ = 0.684 at day 50, and that at day 50 the culture correlates near-identically with every in vivo stage from day 41 to day 64 (ρ = 0.671-0.684), with no distinct counterpart among them. Extended culture therefore buys expression of late disease genes at the price of a less well-defined developmental state. Two further considerations compound this. These late-expressed genes act within the axonal, synaptic, and excitable-membrane compartments of the cell, and the developmental programs that build those compartments are the three showing the weakest temporal concordance. A disease gene may therefore be expressed while the cellular context in which it operates is assembled in a different order. This offers a mechanistic account of the variability reported for late-emerging phenotypes such as intrinsic hyperexcitability, which depends on the ion channel and excitability module (ρ = +0.001). We present this as an implication of the two analyses rather than a direct measurement, but the practical consequence is specific: late-expressed disease genes are the set for which maturation-directed interventions, rather than longer culture alone, are required.

### 3.4 Muscle-conditioned medium selectively remodels extracellular and metabolic programs and enhances spontaneous electrophysiological activity in iPSC-derived motor neurons

Hypothesizing that the incomplete maturation observed in our iPSC-MNs is attributable to a lack of late-stage exogenous cues required to drive motor neuron development in vivo, we tested whether introduction of muscle-derived signals could advance activity- and target-dependent programs that failed to track with in vivo development. Conditioned medium from human fetal skeletal myotubes (SkMCM, PCD 94) was applied to iPSC-MNs from day 18, and its impact was assessed by transcriptomic profiling after 6 days of treatment, electrophysiological recording after continuous treatment to day 40, and proteomic characterization of the medium. SkMCM produced a selective transcriptional shift, with induction of ECM and basement-membrane genes, suppression of the cholesterol-synthesis program toward later embryonic levels, and downregulation of progenitor-associated genes, whereas synaptic and ion-channel programs were not detectably advanced. These transcriptomic changes were accompanied by enhanced network activity on MEAs after prolonged treatment, demonstrating that iPSC-MNs retain responsiveness to extrinsic cues well into late stages of in vitro differentiation. Notably, neurotrophic factor supplementation already present in the standard protocol was insufficient to drive this shift, indicating that SkMCM contains signals not replicated by canonical neurotrophic support.

Proteomic characterization of SkMCM points toward two non-exclusive routes linking the medium to these responses. First, SkMCM was rich in basement-membrane components (collagen IV, nidogens, laminins including LAMA4), and motor neurons exposed to it upregulated the same class of genes (COL4A2, NID1). Fetal myotubes may therefore supply a basal-lamina-like substrate, together with the neural adhesion molecule NCAM1, that supports neurite growth and synapse formation before physical contact, consistent with the increase in network bursting and synchrony. Second, SkMCM contained the lipoproteins APOE and APOA1, and treated motor neurons downregulated cholesterol synthesis. Lipoprotein-delivered cholesterol promotes synapse formation in cultured neurons, and SkMCM may thus provide an exogenous cholesterol source that shifts neurons from synthesis toward uptake. Both routes are hypotheses that can be tested directly, for example by depleting APOE or blocking lipoprotein uptake, supplementing defined lipoproteins, or interfering with laminin-integrin binding. Several limitations constrain interpretation. Conditioned medium is a complex mixture, and the observed effects cannot be attributed to any single protein without gain- and loss-of-function experiments. Because no conditioned medium from non-muscle cells was tested, the effects cannot yet be attributed specifically to muscle, and plasma proteins carried over from the growth medium also contribute to the mixture. In addition, neurotrophins such as BDNF and GDNF act at picomolar concentrations below the detection range of mass spectrometry^61–63^, so their absence from the protein list does not exclude their presence in SkMCM. The effect of SkMCM on network activity rests on the functional data and does not depend on resolving which individual mediators are responsible. In practice, these data suggest that iPSC-MN cultures may benefit from basement-membrane substrates and lipoprotein support.

### 3.5 Limitations and Future directions

Several limitations should be considered. First, the in vivo reference lacks Carnegie stage 18 (approximately post-conception days 44-46), the window between arrival of motor axons in the limb and formation of the first neuromuscular junctions,^64–66^ and this gap coincides with a change in capture method from whole-cell (embryonic) to single-nucleus (fetal) sequencing. The correlation drop across this boundary (ρ = 0.42, versus 0.91 and 0.97 for the flanking transitions) therefore combines developmental and technical differences, and the same applies to differential expression at the CS19-to-day 49 transition. However, 55% of the total in vivo decline in correlation accumulates within each dataset, where capture method is constant, so comparisons within each source dataset are robust while those across the boundary are approximate. Second, the in vitro data derive from a single iPSC line, WTC11, a healthy-donor line that is among the most extensively characterized human iPSC lines, chosen so that the in vitro reference is anchored to a line with abundant complementary data. The specific concordance values are properties of this line and protocol, and although the ordering of concordant and discordant programs is expected to generalize, this is currently an expectation that remains to be tested. Third, off-target populations were intentionally retained; most are expected companions of ventral spinal patterning, but this categorization was not quantitatively validated. Finally, the programs that remained discordant, and that SkMCM did not advance, may require inputs that soluble factors cannot provide, such as physical contact with muscle, patterned activity, or glial support; co-culture systems evaluated with the concordance metrics developed here are a natural next step.

## 4. Conclusion

By benchmarking a time-resolved transcriptomic map of iPSC-derived motor neurogenesis against primary human embryonic and fetal motor neuron development, this study places every in vitro timepoint within a continuous developmental coordinate system, to our knowledge the first such alignment for human motor neurons. Within this framework, post-mitotic maturation resolves into temporally ordered transcriptional transitions, and a widely used SHH/RA-based protocol captures embryonic motor neuron identity but does not reach fetal transcriptomic states. This shortfall is selective rather than global: cholinergic and subtype specification programs are temporally concordant with in vivo development, whereas axon growth and guidance, synapse assembly, and ion channel and excitability programs are not, localizing the deficit to programs whose in vivo induction depends on target-derived and activity-dependent signals. Muscle-derived soluble factors enhanced spontaneous electrophysiological activity, increasing firing and bursting, and transcriptionally remodeled extracellular and metabolic programs even at late differentiation stages. The fact that synaptic and ion-channel gene programs remained unchanged further separates deficits that respond to secreted cues from those that likely require physical contact, patterned activity, or glial input. More broadly, the framework reframes a question that has remained qualitative across the iPSC field. Rather than asking whether cells express canonical markers, it asks which programs are concordant, at what fidelity, and which signals would be required to rescue those that are not. The result is a module-resolved and actionable workflow, applicable to other iPSC-derived cell types for which a developmental reference exists, with direct consequences for disease modeling, target validation, and drug screening.

## 5. Materials and Methods

### Resource availability

Requests for further information and resources should be directed to and will be fulfilled by the lead contact, David L. Mack. This study did not generate new unique reagents.

### Data and code availability

Single-cell RNA sequencing data from iPSC-derived motor neurons (differentiation time course and SkMCM treatment) have been deposited at GEO (GSE349383). Processed single-nucleus RNA sequencing data from human embryonic and fetal spinal cord have been deposited at GEO (GSE349368); raw sequencing reads from these specimens will be deposited in dbGaP under controlled access. All will be publicly available as of the date of publication. Mass spectrometry raw files and FragPipe/DIA-NN search outputs have been deposited at MassIVE (MSV000103412) and ProteomeXchange (PXD084970) and will be publicly available as of the date of publication. All original code has been deposited at GitHub (https://github.com/RSC-RP/UW_NDRG_Single_Cell_Transcriptomics) and will be archived at Zenodo upon publication. Any additional information required to reanalyze the data reported in this paper is available from the lead contact upon request.

### Maintenance of human iPSC lines

WTC11 iPSCs, reprogrammed from a healthy donor’s fibroblasts, were obtained from the Gladstone Institute (CA). Colonies were expanded in mTeSR+ medium (StemCell Technologies) until reaching approximately 60% confluency, then cryopreserved in mFreSR (StemCell Technologies) and stored in liquid nitrogen. For thawing and plating, 10 cm culture dishes were coated with Matrigel (Thermo Fisher Scientific) diluted 1:60 in DMEM/F12 and incubated overnight at 37 °C with 5% CO_2_. Frozen vials were thawed at 37 °C, centrifuged at 300 x g for 3 minutes, and the pellet resuspended in mTeSR+ supplemented with 10 µM Y-27632 (ROCK inhibitor, Thermo Fisher Scientific). Y-27632 was removed the following day, and cells were maintained in mTeSR+ with daily media changes. At 60% confluency, cells were dissociated with TrypLE 1X (Invitrogen) for 5 minutes at 37 °C, diluted with PBS containing Ca^2+^ and Mg^2+^, centrifuged, and replated onto fresh Matrigel-coated plates. Colonies with irregular morphologies were manually removed using a sterile, fire-polished glass pipette.

### Differentiation of iPSCs into spinal motor neurons

On day −1, WTC11 iPSCs (passages 45-60) were dissociated into single cells with TrypLE and plated onto Matrigel-coated 6-well plates at 3×10^5^ cells per well in mTeSR+. Differentiation was initiated on day 0 using a monolayer small-molecule protocol as previously described.^35,36^ Throughout differentiation, cells were maintained in a basal medium of DMEM/F12 and Neurobasal (1:1) supplemented with 1× N2, 1× B27, 1× GlutaMAX, 1× non-essential amino acids, 1× penicillin-streptomycin, and 0.4 µg/mL ascorbic acid. From day 0 to day 4, the basal medium was supplemented with 10 µM SB431542, 0.2 µM LDN193189, and 3 µM CHIR99021 to induce neuroepithelial identity. On day 5, cells were dissociated with TrypLE and replated onto Matrigel-coated 6-well plates at 3 × 10^6^ cells per well. From day 5 to day 10, they were cultured with 10 µM SB431542, 0.2 µM LDN193189, 1 µM CHIR99021, 1 µM all-trans retinoic acid (RA), 0.5 µM purmorphamine (Pur), and 1 µM Smoothened agonist (SAG) for caudal and ventral spinal patterning. On day 11, cells were again replated at 3 × 10^6^ cells per well and cultured from day 11 to day 17 with 1 µM RA, 0.1 µM Pur, and 0.1 µM SAG to expand motor neuron progenitors.

On day 18, cells were dissociated with TrypLE and replated onto surfaces coated with 0.01% poly-L-ornithine and 10 µg/mL laminin at assay-specific densities (2×10^5^ cells per well of a 24-well plate unless otherwise stated). From day 18 to day 50, cells were maintained in basal medium supplemented with 10 ng/mL each of BDNF, GDNF, CNTF, and IGF-1. For the longitudinal single-cell time course, neuronal enrichment reagents (Compound E, CultureOne) were intentionally omitted to preserve the full cellular heterogeneity of the differentiating culture for unbiased longitudinal transcriptomic profiling. For MEA comparisons of SkMCM-treated and untreated cultures, both conditions received Compound E (0.2 µM) from day18.

### Immunocytochemistry

Cells cultured on glass-like polymer-bottom plates were fixed with 4% paraformaldehyde for 15 minutes at room temperature, permeabilized with 0.2% Triton X-100, and blocked with 5% goat serum in PBS for 1 hour. Primary antibodies diluted in 0.5% BSA/PBS were applied overnight at 4 °C. Cells were washed three times with PBS, incubated with secondary antibodies for 2 hours at room temperature, washed again, and counterstained with DAPI. Confocal images were acquired at the Garvey Imaging Core (University of Washington ISCRM) using a Leica SP8 Confocal System with Leica LAS X software at 12-bit resolution (2048 x 2048 pixels). Primary antibodies were: mouse anti-OCT4 (1:200), mouse anti-SOX2 (1:200), rabbit anti-PAX6 (1:200), mouse anti-FOXP1 (1:200), rabbit anti-HB9 (1:200), mouse anti-VAChT (1:200), rabbit anti-MAP2 (1:200), mouse **anti-SV2A** (1:200) (all Thermo Fisher Scientific); goat anti-ChAT (1:200, R&D Systems); mouse anti-Desmin (1:200), mouse anti-MyoD (1:200) (all Abcam), rabbit-anti-Titin (1:10) (DSHB).

### Multielectrode array electrophysiology

Spontaneous population activity was recorded on 48-well CytoView MEA plates (16 electrodes per well) using a Maestro Pro system and AxIS Navigator software (version 3.12; Axion Biosystems) at 37 °C and 5% CO2. iPSC-MNs were plated at 100,000 cells per well on day 18. Signals were sampled at 12.5 kHz, median-referenced, and digitally filtered with a 200 Hz high-pass (IIR) and a 3 kHz low-pass (Kaiser window) filter. Spikes were detected using an adaptive threshold crossing method set at 5× the standard deviation of the estimated noise on each electrode. Electrodes recording at least 5 spikes/min were classified as active, and weighted mean firing rate was calculated as the mean firing rate across active electrodes within each well. Single-electrode bursts were detected using an inter-spike interval (ISI) threshold algorithm and defined as at least 5 consecutive spikes with ISIs of 100 ms or less. Burst percentage was calculated as the proportion of spikes occurring within bursts, and burst frequency as the number of bursts per second on bursting electrodes. Network bursts were defined as at least 50 spikes with ISIs of 100 ms or less with a minimum of 35% participating electrodes, and network burst percentage was calculated as the proportion of spikes occurring within network bursts. Network synchrony was quantified as the area under the normalized cross-correlation function using a 20 ms synchrony window. All metrics were computed per well in AxIS Navigator and averaged across wells within each differentiation; differentiation means were used for statistical comparison.

For longitudinal maturation profiling, recordings were performed daily from day 20 to day 27, and weighted mean firing rate, burst percentage, and network burst percentage were quantified. To assess the effects of skeletal muscle conditioned medium (SkMCM), cultures were treated with SkMCM continuously from day 18, while untreated control cultures were maintained in parallel without SkMCM; both conditions were recorded daily from day 22 to day 40. Weighted mean firing rate, burst percentage, burst frequency, and network synchrony were quantified at day 40, and each SkMCM-treated differentiation batch was compared with its paired untreated control recorded on the same day (n = 3 independent differentiations; 20 wells per condition in total, 8, 6, and 6 per differentiation). Differentiation means were compared by two-tailed paired t-test.

### Whole-cell patch-clamp electrophysiology

Whole-cell current-clamp recordings were performed on day 45-50 iPSC-MNs using an inverted DIC microscope (Nikon) with an EPC10 amplifier and Patchmaster software (HEKA). Cells were perfused with Tyrode’s solution (140 mM NaCl, 5.4 mM KCl, 1.8 mM CaCl2, 1 mM MgCl2, 10 mM glucose, 10 mM HEPES). The intracellular solution contained 120 mM L-aspartic acid, 20 mM KCl, 5 mM NaCl, 1 mM MgCl2, 3 mM Mg-ATP, 5 mM EGTA, and 10 mM HEPES. Borosilicate glass pipettes (2-6 MΩ; World Precision Instruments) were used, and membrane potentials were corrected for the calculated liquid junction potential. Firing properties were assessed with 500 ms depolarizing current steps from −30 to +70 pA in 10 pA increments. A total of 10 cells from 2 differentiations were recorded. All reagents were from Sigma-Aldrich.

### Single-cell RNA sequencing of iPSC-MNs

To construct a longitudinal transcriptomic atlas of human motor neuron differentiation, cells from a single differentiation batch of WTC11 iPSCs were collected across 15 developmental timepoints spanning day −1 to day 50. Cells harvested at days −1, 3, 5, 8, 11, 15, 18, 21, 24 and 27 were cryopreserved immediately, whereas cells from days 30, 35, 40, 45 and 50 were processed fresh. The 15 timepoints were then processed in three sequential pools of five for library preparation and sequencing. All libraries were prepared using the 10x Genomics Chromium Next GEM Single Cell 3’ Kit v3.1, targeting 10,000 recovered cells per library from an input of 12,000 cells. Library quality and fragmentation were confirmed by Bioanalyzer (Agilent). Sequencing was performed on an Illumina NextSeq2000 at the University of Washington’s ISCRM Genomics Core at approximately 20,000 reads per cell. FASTQ reads were aligned to the GRCh38 reference transcriptome (v3.0.0) using Cell Ranger (v7.0.1). Days 35, 40, 45 and 50 were each sequenced as two independent libraries. Both libraries from these timepoints were retained for the atlas-level analyses (Figures 2 and S2-S5), where cell-type assignment is robust to sequencing depth and additional cells improve cluster resolution and label-transfer confidence. For the maturation and benchmarking analyses (Figures 3-5), which compare pseudobulk expression profiles across timepoints, a single library was used at each of these timepoints, selected by genome mapping rate (88.9-94.8% versus 67.2-79.6%), so that library characteristics were comparable along the time axis.

### Single-nucleus RNA sequencing of human fetal spinal cord

Two complementary in vivo reference datasets were used. The Rayon et al.^41^ dataset, covering Carnegie stages CS12 through CS19 (post-conception days 26-47), was obtained as published and used directly for integration. For the fetal reference, spanning post-conception days 49 through 88, we generated a single-nucleus dataset in this study (UW NDRG) from snap-frozen spinal cord specimens obtained from the University of Washington Birth Defects Research Laboratory (UW BDRL) following elective surgical termination of pregnancy, under institutional approval. Nuclei were isolated from each specimen using the Chromium Nuclei Isolation Kit (10x Genomics) by mechanical homogenization in lysis buffer and sequential centrifugation to remove debris, without FACS enrichment. Isolated nuclei were processed for snRNA-seq using the Chromium NextGEM Single Cell 3’ Reagent Kits v3.1. Libraries were prepared with the same reagent kit and sequenced on the same instrument as the iPSC-derived samples, at approximately 25,000 to 141,000 reads per nucleus.

### Generation of skeletal muscle-conditioned medium

Fresh fetal lower limb tissue from a post-conception day 94 male specimen was obtained from the UW BDRL, where it was held in HBSS at 4 °C until collection the following day. Tissue was processed within 2 hours of receipt: overlying skin and adipose tissue were removed, and the quadriceps muscle was minced and digested with 0.05% trypsin-EDTA (Thermo Fisher Scientific) in two sequential 20-30 minute incubations on a rocker at room temperature. The dissociated suspension was centrifuged and resuspended in myoblast growth medium (DMEM/F12 supplemented with 10% FBS, 1% NEAA, 2% B27 with insulin, 100 nM insulin, 1 µM dexamethasone, and 40 ng/mL FGF-2). To enrich for myogenic progenitors, the suspension was pre-plated on uncoated dishes for 20 minutes at 37 °C, and the non-adherent fraction was transferred to Matrigel-coated dishes. Myogenic identity was confirmed by immunostaining for Desmin and MyoD, sarcomeric organization following differentiation by Titin immunostaining, and contractile function in three-dimensional engineered muscle tissues (see below). For conditioned medium generation, passage 0 myoblasts were differentiated in DMEM/F12 containing 2% horse serum for 24 hours, washed three times with PBS, and then incubated for 24 hours in serum-free motor neuron basal medium lacking neurotrophic factors. The collected skeletal muscle conditioned medium (SkMCM) was mixed 1:1 with fresh motor neuron basal medium, supplemented with 10 ng/mL each of BDNF, GDNF, CNTF, and IGF-1, and applied daily to iPSC-MNs from day 18 to day 24 for transcriptomic profiling and from day 18 to day 40 for MEA recordings.

### Single-cell RNA sequencing of SkMCM-treated iPSC-MNs

For transcriptomic profiling of SkMCM effects, WTC11 iPSC-MNs at day 24 post-induction were dissociated and processed as two independent conditions: untreated (UT) and SkMCM-treated (+SkMCM; 6 days of continuous treatment from day 18). The SkMCM-treated condition comprised two independently prepared batches of conditioned medium used as biological replicates, each applied to a separate culture and sequenced as an independent library. Libraries were prepared using the 10x Genomics Chromium Next GEM Single Cell 3’ Kit v3.1 and sequenced on an Illumina NextSeq2000 cartridge kit, from an input of 12,000 cells targeting 10,000 recovered cells per library, as described above for the longitudinal atlas. FASTQ reads were aligned to GRCh38 (v3.0.0) using Cell Ranger (v7.0.1). Quality control and preprocessing followed the same pipeline as the iPSC-MN atlas (see below). Analyses were restricted to cells annotated as motor neurons. Differentially expressed genes between pooled SkMCM-treated and untreated **cells were** identified using a two-sided Wilcoxon rank-sum test with Benjamini-Hochberg correction, as for the time-course analysis (see below); DEGs were defined as adjusted p < 0.05 and |log2FC| ≥ 0.5, with the same direction of change in each SkMCM replicate. Preranked gene set enrichment analysis was performed with GSEApy (prerank; GO Biological Process and Cellular Component 2023; gene-set size 15-400; 1,000 permutations; seed 42) on the 4,682 genes detected in more than 5% of cells, ranked by sign(log2FC) × −log10(p). The cholesterol-synthesis score (Fig. 6E) was the mean log-normalized expression of the 12 leading-edge genes of “cholesterol metabolic process” per sample; the SkMCM value at day 24 was obtained by scaling the untreated day-24 score by the SkMCM/untreated ratio. Module-level similarity to the in vivo references was assessed with the same pseudobulk Spearman correlations as in Fig. 4, with 1,000 bootstrap resamples of cells. The day 24 readout was selected before analysis because the motor neuron fraction peaks at this timepoint and declines thereafter (**Fig. 2F**), minimizing dilution of the motor neuron signal by co-emerging non-target populations. Because the maturation deficit identified in Fig. 4 is defined at later stages, a matched late-stage transcriptomic readout under sustained treatment was not obtained and remains a limitation of this design.

### Contractility measurement of 3D engineered muscle tissue

Three-dimensional engineered muscle tissues (EMTs) were generated from passage 1 fetal myoblasts in Mantarray casting plates (Curi Bio) and analyzed as previously described.^67,68^ Briefly, 750,000 myoblasts per tissue were suspended in growth medium containing 20% Matrigel, 3.33 mg/mL fibrinogen, and 2 U/mL thrombin (150 µL per tissue) and cast around the two-post array. After 1 day in growth medium, tissues were transferred to low-serum (2%) medium to induce myoblast fusion, supplemented with aminocaproic acid (2 g/L, increased to 5 g/L from day 7) to limit fibrin degradation. Contractile force was quantified on the Mantarray platform, which measures post deflection by magnetic sensing and converts it to force using the post’s mechanical properties. Tissues were electrically stimulated (10 V, 5 ms pulses) at 1 Hz on days 8, 10, 12, 14, 16, and 18 after fusion induction, and peak contractile force was quantified **(Fig. S7C, S7D)**. Force traces were analyzed using Curi Bio analysis software, Pulse3D ver. 1.4.

### Single-cell RNA sequencing data processing and quality control

Raw FASTQ reads were aligned to GRCh38 using Cell Ranger (v7.0.1). Downstream analyses were performed in Seurat (v5.0). Doublets were identified using scDblFinder (v1.13) in cluster-based mode using each sample’s variable features; cells classified as doublets were removed. Low-quality cells were filtered using the isOutlier function from the scuttle package (MAD threshold of 3), excluding cells with elevated mitochondrial transcript fractions, reduced ribosomal fractions, or outlying UMI counts and gene detection numbers. Ambient RNA contamination was estimated per sample and corrected using SoupX (v1.6.0), with contamination fractions averaged across all timepoints to stabilize estimates. After filtering, 86,943 cells were retained. Median genes per cell were computed for each timepoint and averaged across timepoints (3,968). The fixed reference lines in Fig. S2 (30% ribosomal and 10% mitochondrial fractions) are shown for orientation only; filtering used the MAD-based thresholds described above.

### Reference integration and cell-type annotation

Cell-type annotation of iPSC-derived cells was performed using scANVI (scvi-tools v1.1.5) with a reference model trained on integrated data from Rayon et al.^41^ and Andersen et al.^42^. Cell-type labels were harmonized prior to integration. The iPSC query dataset was integrated using a scANVI query model trained with 7,000 Pearson residual highly variable genes and weight_decay = 0.0 to preserve the reference latent space. Cell types absent from the reference were manually annotated based on marker expression and cluster identity. UMAP visualization and Leiden clustering were performed on the SCANVI latent representation. For module-level and correlation analyses, motor neuron populations (vMN and sMN) from both datasets were subset and re-integrated using SCANVI to generate a unified motor neuron embedding used for Spearman correlation and differential expression analyses. Prediction confidence was defined as the maximum label probability per cell and summarized against a threshold of 0.7 **(Fig. S3D).**

### Trajectory analysis and fate mapping

Developmental lineage progression from iPSC to motor neuron was reconstructed using the CellRank2 framework. The CellRank’s RealTimeKernel integrated transitions across and within timepoints using optimal transport-informed coupling with SCANVI-derived molecular similarity (k = 15, cosine metric). The resulting transition matrix was analyzed with the GPCCA estimator to define macrostates, assign initial and terminal states, and compute cell-wise fate probabilities. RNA velocity was estimated independently from spliced and unspliced counts with velocyto as an orthogonal validation. Cell flow between annotated cell types across consecutive timepoints was visualized with the CellRank single-flow plot (Fig. S4A). Terminal states (Fig. S4B) included progenitor states that persisted to the end of the time course (NPC 3-5 and DP). Lineage driver genes for each motor neuron terminal state were ranked by the correlation between gene expression and fate probability (CellRank lineage drivers), and their expression trends across differentiation days were smoothed with generalized additive models for display **(Fig. S5)**.

### Pseudobulk differential expression analysis

Pseudobulk profiles were generated for each developmental timepoint by summing raw counts across all motor neuron-annotated cells within that timepoint. Marker genes for each timepoint (Fig. 3A) were identified with Seurat FindAllMarkers (Wilcoxon rank-sum test, each timepoint versus all others; |log2FC| ≥ 1, min.pct = 0.5), and the top 30 genes per timepoint ranked by log2FC were displayed as row z-scores of log1p-transformed pseudobulk expression, without clustering. The motor neuron UMAP (Fig. 3C) was computed in Scanpy on SoupX-corrected counts (library-size normalization and log1p transformation, scaling, 30 principal components on all expressed genes, cosine k-nearest-neighbor graph with k = 50, min_dist = 0.1, seed 42). Differentially expressed genes (DEGs) between consecutive timepoints were identified among the 11,709 MN-annotated cells using a two-sided Wilcoxon rank-sum test with tie correction and Benjamini-Hochberg adjustment (Scanpy rank_genes_groups). Effect sizes were computed as log2 ratios of library size-normalized mean expression between the two timepoints, and DEGs were defined as |log2FC| ≥ 0.4 and adjusted p ≤ 0.05. scVI differential expression statistics were computed alongside and are included in the code repository but were not used for DEG selection.

### Pairwise transcriptomic correlation analysis

Global and module-specific pairwise Spearman correlations between in vitro and in vivo timepoints were computed on pseudobulk profiles, defined as the mean log-normalized expression across all motor neurons at each timepoint. For global analyses, all 2,085 genes in the integrated object were used. The object comprises the 2,000 most highly variable genes together with 85 curated functional genes that were specified before model training and fell outside the highly variable set; a further 69 curated genes were already among the 2,000, giving 154 curated genes in total. In addition to the six module gene sets (Table S1), the curated set included genes related to oxidative stress, mitochondrial function, postsynaptic scaffolding, neurotrophic ligands and ALS, together with reference housekeeping genes; the full list is provided in the code repository. For module-specific analyses, curated gene sets were defined for six functional categories: MN identity and specification, axon growth and guidance, synapse assembly, cholinergic transmission, ion channels and excitability, and neurotrophic signaling. The genes were selected from literature as the most well-defined genes associated with each function in neuronal development and are listed in Table S1. Curated genes not captured in the integrated object were excluded. Log-normalized counts were used rather than the scANVI-denoised layer so that the correlations reflect measured expression rather than expression reconstructed by the model decoder, which is conditioned on the reference latent space. This also places the pairwise correlation analysis (Fig. 4) and the peak-timing concordance analysis (Fig. 5) on the same expression layer and the same gene sets (Table S1), so that the two analyses are directly comparable. The batch-corrected layer was not used for these comparisons because it compresses the differences the analysis is intended to measure: across the same comparisons it raises the correlation between consecutive in vivo stages drawn from different source datasets from ρ = 0.42 to ρ = 0.95, and the global correlations of the earliest and latest in vitro timepoints with their best-matching in vivo stages (day 15 vs day 26; day 50 vs day 88) from ρ = 0.86 and 0.58 to ρ = 0.98 and 0.97. Results were visualized as heatmaps with in vitro timepoints on the x-axis and in vivo stages on the y-axis. Heatmaps in Fig. 4D were generated in Python (matplotlib) with a color scale shared across modules and clipped at ρ = 0.3 and 0.9.

### Temporal concordance analysis

To assess whether the sequential order of gene activation within each functional module is conserved between systems, we performed a peak-timing concordance analysis on motor neurons from the integrated dataset. For each system, pseudobulk profiles were computed as the mean log-normalized expression across all motor neurons at each timepoint (in vitro, 10 timepoints from day 15 to day 50; in vivo, 11 stages from post-conception day 26 to day 88, ordered chronologically). For each gene, the timepoint of maximal pseudobulk expression was identified and expressed as a normalized position within its time course (peak index divided by the number of timepoints minus one; 0, first timepoint; 1, last timepoint), placing both systems on a common relative scale despite their different sampling schedules. For each module, the Spearman rank correlation (ρ) between in vitro and in vivo peak positions was computed across genes present in the integrated dataset (gene sets listed in Table S1); modules with fewer than three genes were not analyzed. Significance was assessed by a one-sided permutation test (H1: ρ > 0) in which in vivo peak positions were randomly permuted across genes 1,000 times, and 95% confidence intervals were estimated by bootstrap resampling of genes (1,000 iterations). P values were not corrected for multiple comparisons across modules. Because the permutation test is one-sided and the bootstrap interval two-sided, and because the two procedures resample different quantities, a module may reach the permutation threshold while its bootstrap interval includes zero; both values are reported for each module.

Because peak positions were normalized within each time course, the analysis evaluates conservation of the relative order of gene activation and does not require the two systems to progress on the same absolute timescale or sampling schedule. Peak timing was defined by the single timepoint of maximal expression (ties assigned to the earliest timepoint), and bootstrap confidence intervals are reported to convey the precision of each module-level estimate, including for genes with flat or multimodal temporal profiles.

### Gene ontology enrichment analysis

Gene ontology (GO) enrichment of differentially expressed genes was performed with Enrichr through GSEApy using the GO Biological Process 2023 library. For the iPSC-MN time course (Fig. 3E), upregulated DEGs from each consecutive timepoint pair were tested; lists with fewer than five genes were not tested, and p-values were adjusted by the Benjamini-Hochberg method.

For each transition, the five most significant terms with FDR < 0.05 were displayed after excluding terms with more than 400 genes and terms largely redundant with a higher-ranked term; where fewer than five terms reached FDR < 0.05, the remaining terms were shown at nominal p < 0.05 and identified in the legend. For in vivo transitions (Fig. S6E), DEGs were identified with the same Wilcoxon rule among the 4,792 motor neurons of the integrated reference across 10 consecutive stage pairs (CS12, CS14, CS17, CS19, and post-conception days 49, 56, 59, 64, 72, 79, and 88), using the 2,085 genes of the integration model as the gene universe; ribosomal (RPL, RPS, MRPL, MRPS) and mitochondrial (MT-) genes were removed before enrichment, and terms were selected as for Fig. 3E. Gene set enrichment analysis of SkMCM-treated motor neurons and GO enrichment of the SkMCM proteome are described in the corresponding sections.

### Quantitative proteomics of conditioned medium

SkMCM was collected from three independent batches of differentiated fetal skeletal myoblasts (PCD94). Protein concentration was measured by BCA assay prior to mass spectrometry analysis. Each batch (CM1-CM3; passage 0 myotubes) and unconditioned medium (blank) were analyzed in three technical replicates.

Protein samples were prepared for mass spectrometry using the single-pot solid-phase enhanced sample preparation (SP3) protocol as previously described.^69^ Briefly, 1% SDS and 50 mM Tris was added to conditioned media for protein solubilization. Cysteines on proteins were reduced with 2 mM tris(2-carboxyethyl)phosphine (TCEP) and alkylated with 2 mM chloroacetamide. Washed magnetic Cytiva SpeedBeads (10 μL of a 50 mg/mL suspension) were added to each sample, followed by an equal volume of 100% ethanol. Samples were incubated at room temperature with shaking at 1,000 rpm for 5 minutes to precipitate proteins onto the magnetic beads. Bead-bound proteins were washed three times with 80% ethanol and digested overnight at 37°C with 0.5 μg each of proteomics-grade LysC (Wako) and trypsin (Pierce) in 100 mM triethylammonium bicarbonate (TEAB) while shaking at 1,400 rpm. Peptides were filtered through C4 StageTips, dried completely, and resuspended in 0.1% trifluoroacetic acid (TFA) and 5% acetonitrile in water for LC-MS analysis.

Peptides were separated using an EASY-nLC 1200 system (Thermo Fisher Scientific) equipped with 20-cm fused silica capillary columns (100-μm inner diameter) that were laser-pulled in-house (Sutter P-2000, Novato, CA) and packed with 3-μm, 120-Å reversed-phase C18 beads (Dr. Maisch, Ammerbuch, Germany). Peptides were separated over a 90-minute gradient from 6% to 45% solvent B at a flow rate of 300 nL/min. Solvent A consisted of 0.5% (v/v) aqueous acetic acid, and solvent B consisted of 80% acetonitrile in 0.5% (v/v) acetic acid. Mass spectrometry data were acquired on an Orbitrap Fusion Lumos mass spectrometer (Thermo Fisher Scientific) operating in data-independent acquisition (DIA) mode. MS1 spectra were acquired in the Orbitrap at 120,000 resolution, and MS2 spectra were acquired at 30,000 resolution using 12 m/z isolation windows over a precursor mass range of 400-1,000 m/z.

Raw data files were converted to mzML format using MSConvert (version 3.0.21251-d2724a5). Spectral libraries were generated using MSFragger-DIA^70^ implemented in FragPipe (version 24.0; MSFragger version 4.4.1), and peptide quantification was performed using DIA-NN (version 2.2.0).^71^ Database searches were performed against the UniProt human protein database (downloaded June 1, 2024) supplemented with common contaminants and reverse-sequence decoys, comprising 20,477 target sequences and 20,477 decoy sequences. For MSFragger analysis, precursor and initial fragment mass tolerances were set to 20 ppm. Spectrum deisotoping, mass calibration, and parameter optimization were enabled. Enzyme specificity was set to strict trypsin, allowing up to two missed cleavages. Variable modifications included methionine oxidation, protein N-terminal acetylation, −18.0106 Da on N-terminal glutamic acid, and −17.0265 Da on N-terminal glutamine and cysteine. Carbamidomethylation of cysteine was specified as a fixed modification, and a maximum of three variable modifications per peptide was permitted. For DIA-NN quantification, the false discovery rate (FDR) was set to 1% at the global protein-group, global precursor, and run-specific precursor levels. FragPipe/DIA-NN output files were analyzed using limma.^72^ Protein intensities were log₂-transformed and normalized by subtracting the median log₂ protein intensity of each mass spectrometry run from each individual protein intensity within that run.

Protein abundances were taken from the limma output (682 quantified proteins; median-centered log2 intensities, no imputation). Group A comprised proteins more abundant in SkMCM than in blank medium in all three batches (limma, Benjamini-Hochberg adjusted p < 0.05 and log2FC > 0 in each batch; n = 111). Group B comprised proteins not detected in any blank replicate and detected in at least two of three replicates of every batch (n = 438); no statistic was computed for this group. Proteins were annotated as secreted if they carried the UniProt keyword “Secreted” or a signal peptide without a transmembrane segment (Group A, 32; Group B, 73). GO enrichment was tested against the detected proteome (682 proteins) with a hypergeometric test using the GO Biological Process and Cellular Component 2023 libraries (Enrichr), restricted to gene sets of 5-500 genes with at least three overlapping proteins, with Benjamini-Hochberg correction. For Fig. S8B, all 105 secreted proteins were tested; terms with FDR < 0.05 were ranked, a term was skipped if at least 60% of its proteins overlapped a higher-ranked displayed term, and the top 10 terms were shown, grouped by theme for display. Basement-membrane and lipid-transport proteins marked in Fig. S8A were assigned from the GO Cellular Component term basement membrane (GO:0005604) and GO Biological Process cholesterol and lipid transport terms. For heatmaps, non-detected values were set to the lowest detected log2 abundance in the dataset (13.2) before averaging replicates. Analysis code and annotation tables are provided in the code repository.

## Statistical analysis

All cell culture experiments were performed in at least biological triplicate using 2-3 independent differentiation runs for WTC11 iPSC-MNs, except for single-cell RNA sequencing. For normally distributed data, two-group comparisons used unpaired t-tests and multi-group comparisons used one-way ANOVA with post-hoc correction. For non-normally distributed data, Mann-Whitney U or Kruskal-Wallis tests were used. MEA comparisons between untreated and SkMCM-treated cultures used two-tailed paired t-tests on differentiation means (n = 3). Statistical methods for transcriptomic analyses are described in the relevant subsections above; for single-cell differential expression, adjusted p-values were used to rank and filter genes rather than as sample-level inference. A p-value of 0.05 was used as the significance threshold throughout. Graphical and statistical analyses of experimental data were performed using GraphPad Prism. Transcriptomic and proteomic analyses and figures were generated in Python and R as described above.

## Acknowledgement

We thank the University of Washington Birth Defects Research Laboratory (BDRL) and its Director, Ian A. Glass, for the provision of human embryonic and fetal spinal cord, and fetal skeletal muscle tissue used in this study. Tissue collection and distribution by BDRL is conducted under University of Washington Institutional Review Board approval and is supported by NIH funding under NICHD Grant R24HD000836 (to Ian A. Glass). The proteomics work used an EASY-nLC1200 UHPLC and Thermo Scientific Orbitrap Fusion Lumos Tribrid mass spectrometer purchased with funding from a National Institutes of Health SIG grant S10OD021502. We also thank Dr. Mary Regier, Director of the Genomics Core at the UW Institute for Stem Cell and Regenerative Medicine (UW ISCRM), for her assistance with single-cell and single-nucleus RNA sequencing experiments, and Dr. Philipp Weiler, a postdoctoral fellow at the Memorial Sloan Kettering Cancer Center, for his guidance on applying the *CellRank* pipeline to our trajectory analysis.

This work was supported by NIH grant U44 TR004795 and the Franklin Reedy and Michael Kay Reedy, M.D., ‘62, Res. ‘63 Endowed Fund (both to Alec Smith), and the Larry & Eileen Tietze Gift Fund (to David Mack).

## Author contributions

Conceptualization, C.C., A.S.T.S., and D.L.M.; methodology, C.C.; software, C.C., Y.B., and J.L.S.; formal analysis, C.C., Y.B., J.L.S., and S.-E.O.; investigation, C.C., D.A., and S.-E.O.; resources, I.A.G., BDRL, and S.-E.O.; data curation, C.C., Y.B., and J.L.S.; writing - original draft, C.C.; writing - review & editing, all authors; visualization, C.C. and Y.B.; supervision, A.S.T.S. and D.L.M.; funding acquisition, A.S.T.S. and D.L.M.

---

**Figure S1.**
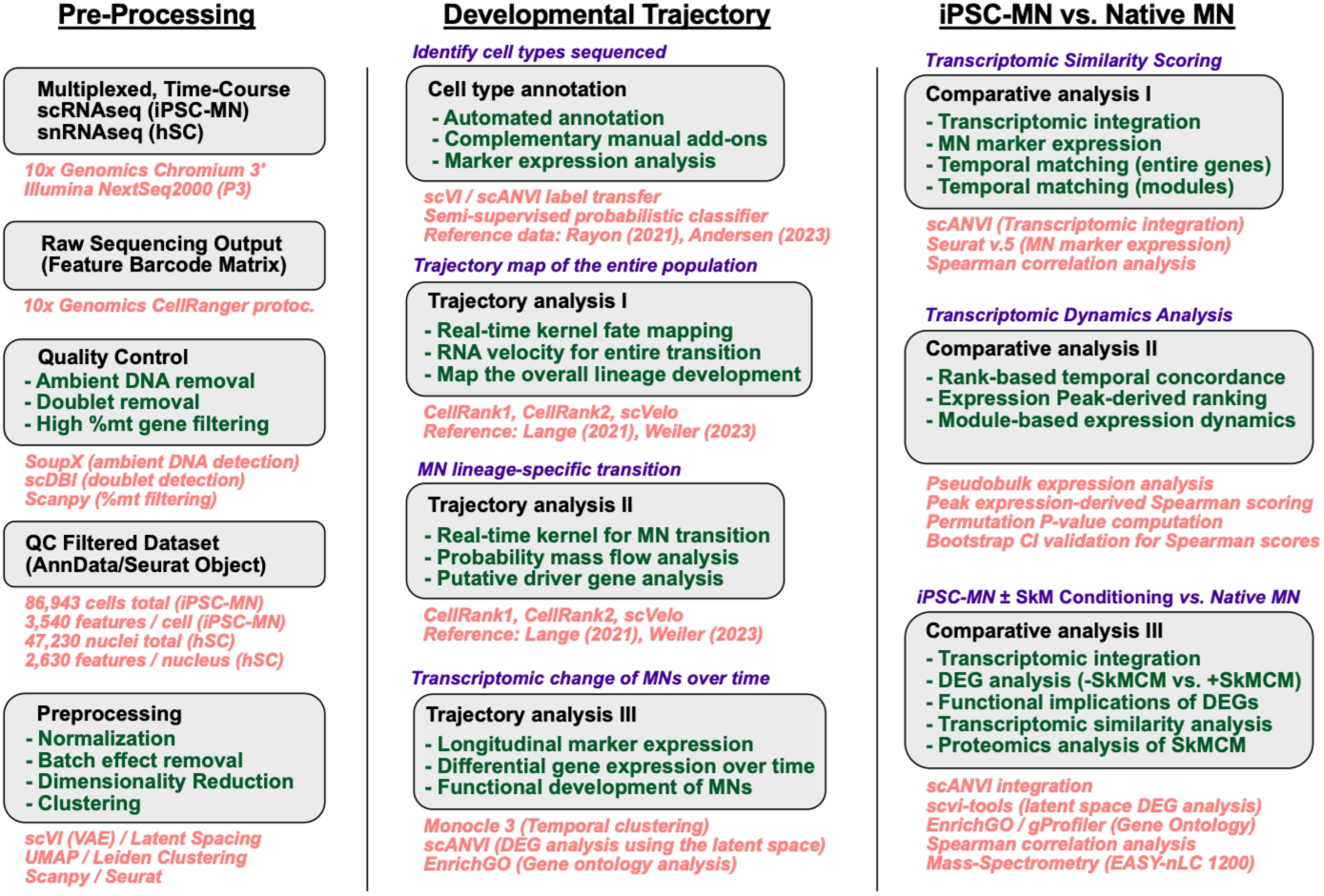
Overview of the single-cell RNA sequencing analysis workflow. Time-course scRNA-seq (iPSC-MN; 10x Chromium 3′) and snRNA-seq (human spinal cord; NextSeq2000) data underwent CellRanger processing, quality control (SoupX, scDblFinder, MAD-based filtering), and preprocessing within an scVI framework. Developmental trajectories were mapped using real-time kernel fate mapping and RNA velocity (CellRank1/2, scVelo), with cell types assigned by scANVI label transfer against published human spinal cord atlases^41,42^. Transcriptomic similarity between iPSC-MN and native spinal motor neurons was assessed via Spearman correlation of pseudobulk expression (Comparative analysis I); rank-based temporal concordance using peak expression-derived Spearman scoring with permutation p-values and bootstrap confidence intervals (Comparative analysis II); and differential expression (Wilcoxon), gene set enrichment analysis, and SkMCM proteomics by mass spectrometry (Comparative analysis III).

**Figure S2.**
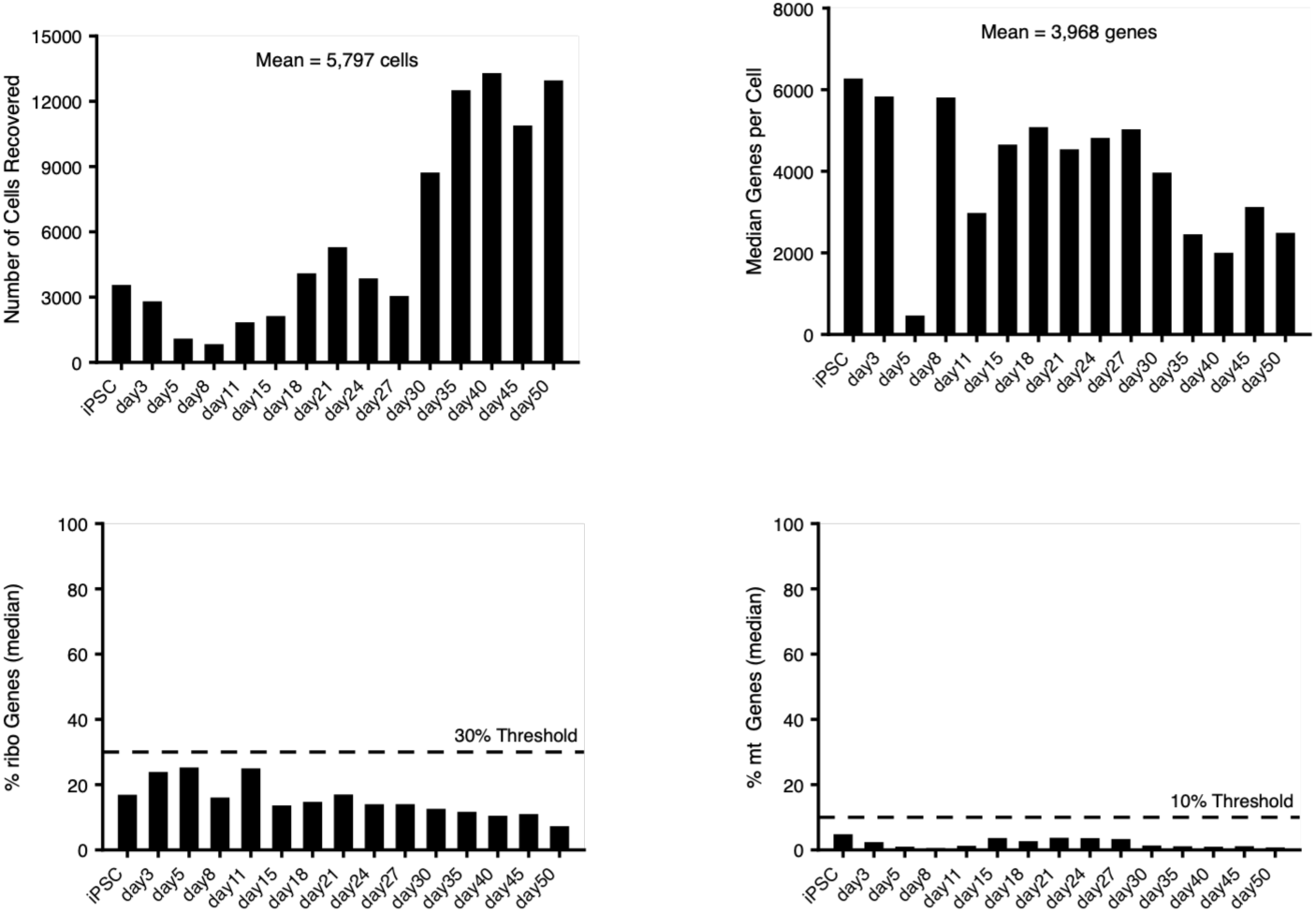
Quality control metrics for single-cell RNA-seq data across iPSC-MN differentiation time points. Number of cells recovered per time point after quality control (top left; overall mean of 5,796 cells per time point). Median number of genes detected per cell (top right; mean of per-time-point medians, 3,968 genes; low at day 5). Median percentage of ribosomal gene counts (bottom left), which is elevated in iPSC and early differentiation stages and declines progressively. Median percentage of mitochondrial gene counts (bottom right), which remains below 10% at all time points. Dashed lines are reference levels; cells were filtered by MAD-based outlier detection (Methods).

**Figure S3.**
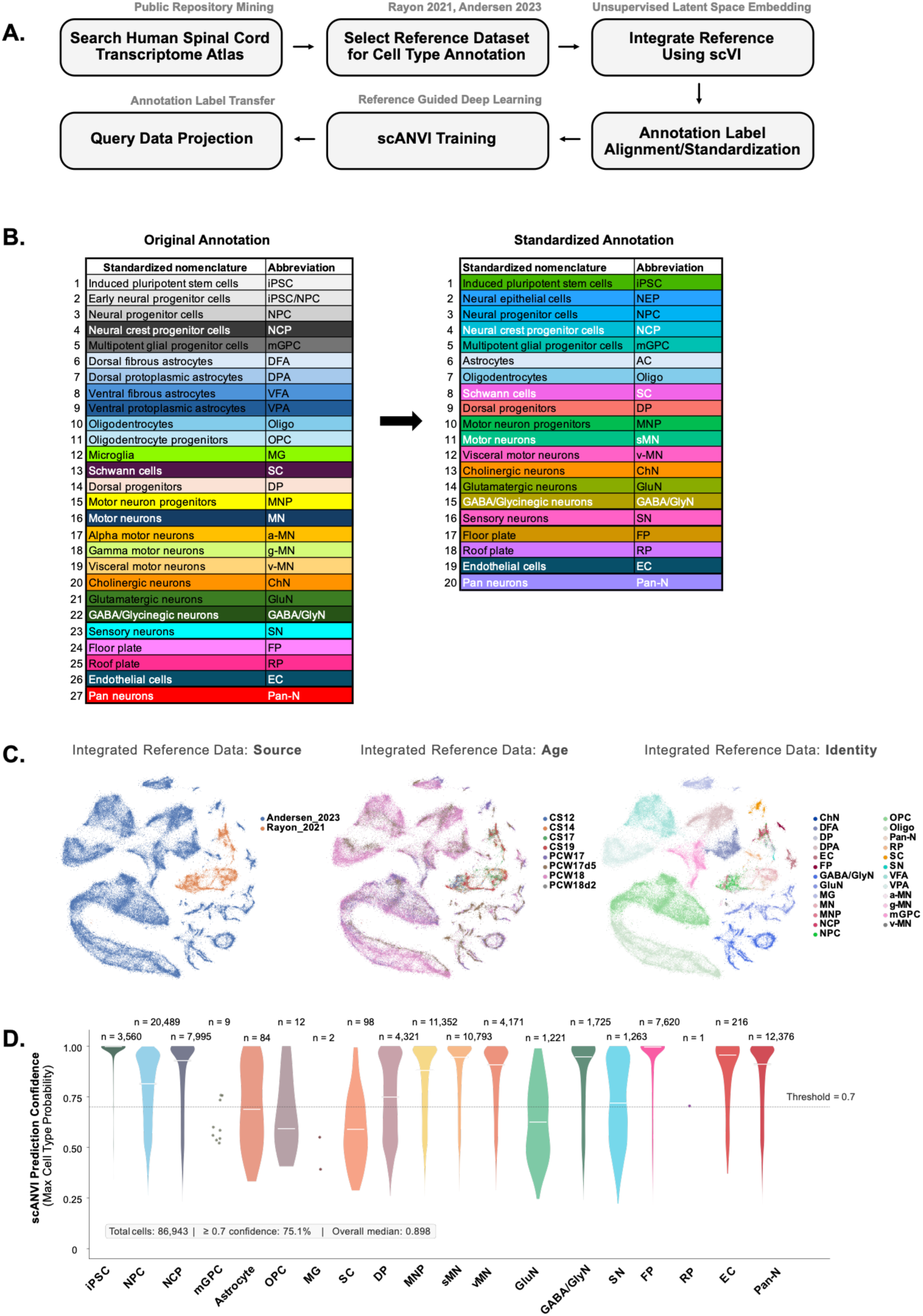
scANVI-based cell type annotation pipeline and prediction confidence. **(A)** Schematic of the cell type annotation workflow. Human spinal cord transcriptome atlases were mined from public repositories, and reference datasets^41,42^ were selected for cell type annotation. Reference data were integrated using scVI (unsupervised latent space embedding), followed by annotation label alignment and standardization. scANVI was then trained on the integrated reference, and cell type labels were transferred to query iPSC-MN data by projection. **(B)** Cell type nomenclature standardization. The original 27-category annotation scheme (left) was consolidated into a 20-category standardized annotation (right) to harmonize labels across the two reference datasets. **(C)** UMAP projections of the integrated reference dataset colored by data source (left), developmental age (middle; CS12-CS19 and PCW17-PCW18d2), and standardized cell type identity (right). **(D)** scANVI prediction confidence (maximum cell type probability per cell) for scANVI-predicted labels before manual refinement. Violins, cell types with n ≥ 10 cells (white line, median); points, rare cell types. Dashed line, confidence threshold of 0.7. Of 86,943 cells, 75.1% exceeded this threshold (overall median = 0.898).

**Figure S4.**
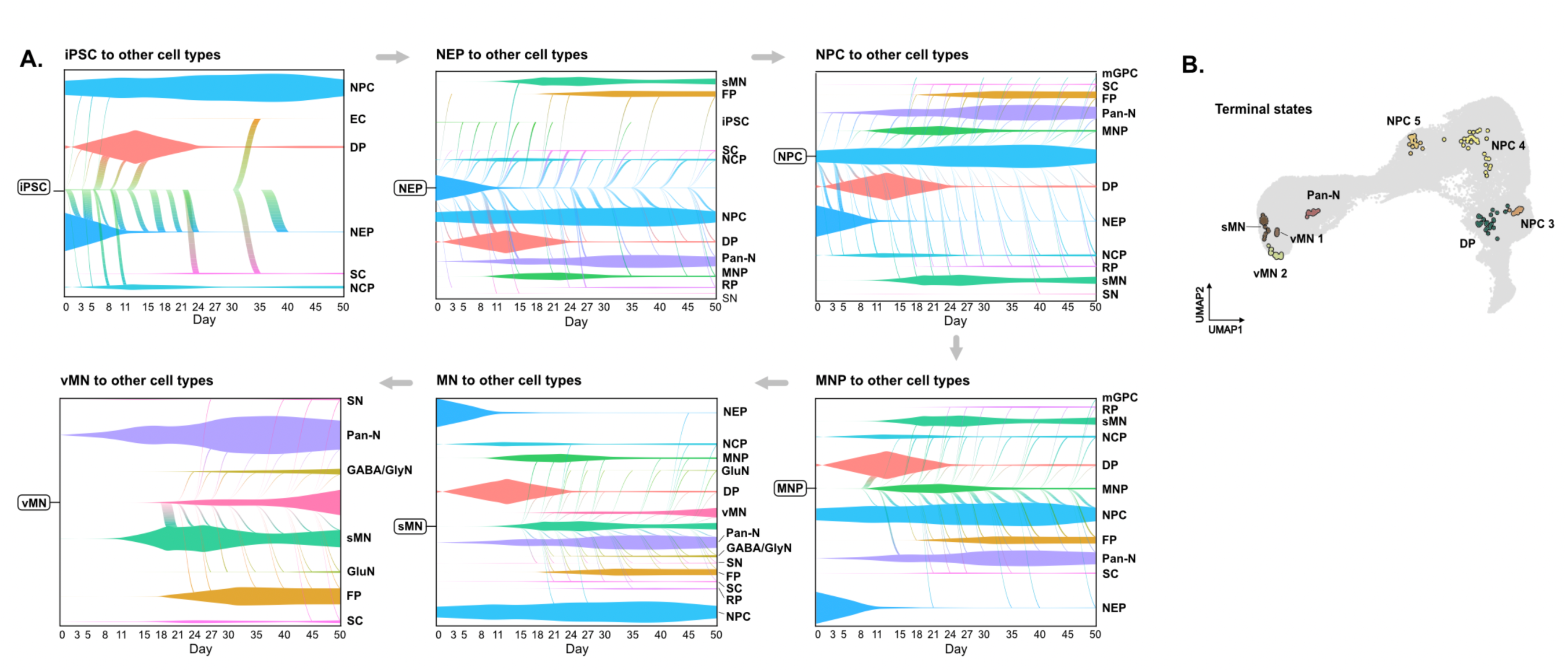
CellRank analysis of cell-state transitions and terminal states. **(A)** Cell flow from a source cell type (boxed label) to other annotated cell types between consecutive timepoints (CellRank RealTimeKernel with optimal-transport couplings; day 0 to day 50); band width, flow magnitude. Panels follow the differentiation sequence iPSC - NEP - NPC - MNP - sMN - vMN. **(B)** Terminal states identified from the same transition matrix (GPCCA macrostates), shown on the UMAP: NPC subclusters (NPC 3–5), motor neuron subtypes (sMN, vMN 1, vMN 2), Pan-N and DP.

**Figure S5.**
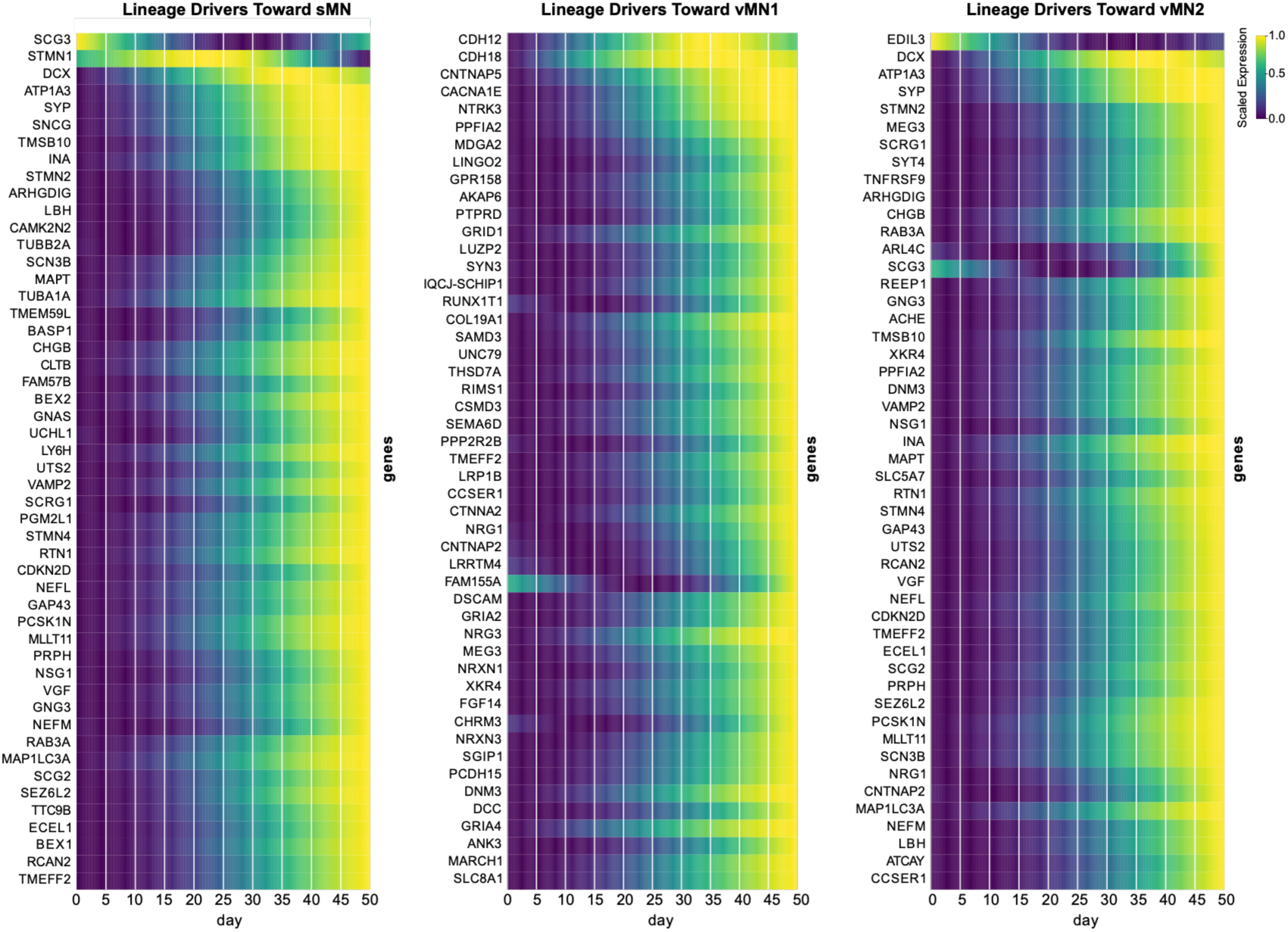
Lineage driver genes along motor neuron trajectories. Top 50 lineage driver genes for each motor neuron terminal state (Fig. S4B): sMN (left), vMN 1 (middle) and vMN 2 (right). Genes were ranked by the correlation between expression and fate probability toward each state (CellRank lineage_drivers), with the highest-ranked genes at the top. Expression trends across differentiation days (day 0 to day 50) were smoothed and scaled to 0-1 per gene.

**Figure S6.**
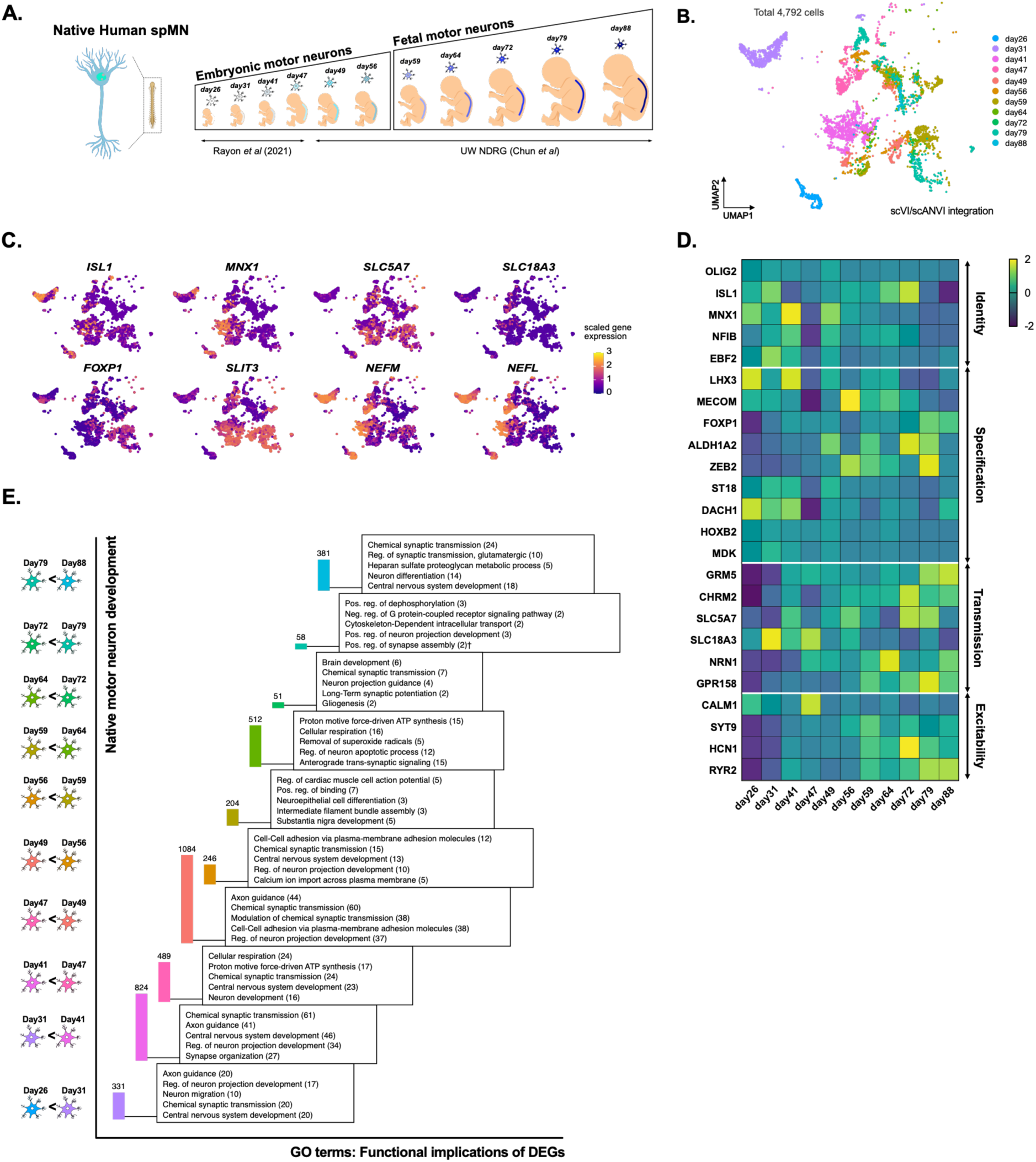
Integration of human motor neuron developmental datasets and characterization of native motor neuron maturation. **(A)** Schematic overview of datasets integrated in this analysis: published embryonic motor neuron data spanning CS12-CS19 (post-conception days 26-47)^41^ and embryonic and fetal motor neuron data spanning post-conception days 49-88 profiled in this study (UW NDRG) from tissue provided by the UW BDRL. **(B)** UMAP of 4,792 MN and vMN cells after scVI/scANVI integration, colored by developmental stage. **(C)** Feature plots of key motor neuron identity and maturation markers: ISL1 and MNX1 (MN identity), SLC5A7 and SLC18A3 (cholinergic), FOXP1 (limb-innervating MN), SLIT3 (axon guidance), and NEFM and NEFL (neurofilaments). Color, min-max scaled expression. **(D)** Heatmap of curated marker genes grouped by category (Identity, Specification, Transmission, Excitability) across developmental stages (CS12 to day 88). Color, z-score of scVI-denoised, batch-corrected expression. **(E)** Number of up-regulated DEGs at each consecutive in vivo transition (Wilcoxon rank-sum test; adjusted p ≤ 0.05, |log2FC| ≥ 0.4; 2,085 integration-model genes) and the five most significant GO Biological Process terms per transition (Enrichr, GO BP 2023; ribosomal and mitochondrial genes excluded from the enrichment input; selection as in Fig. 3E). Parentheses, number of genes per term. †, nominal P < 0.05 only. *, the CS19-to-day 49 transition spans the two source datasets.

**Figure S7.**
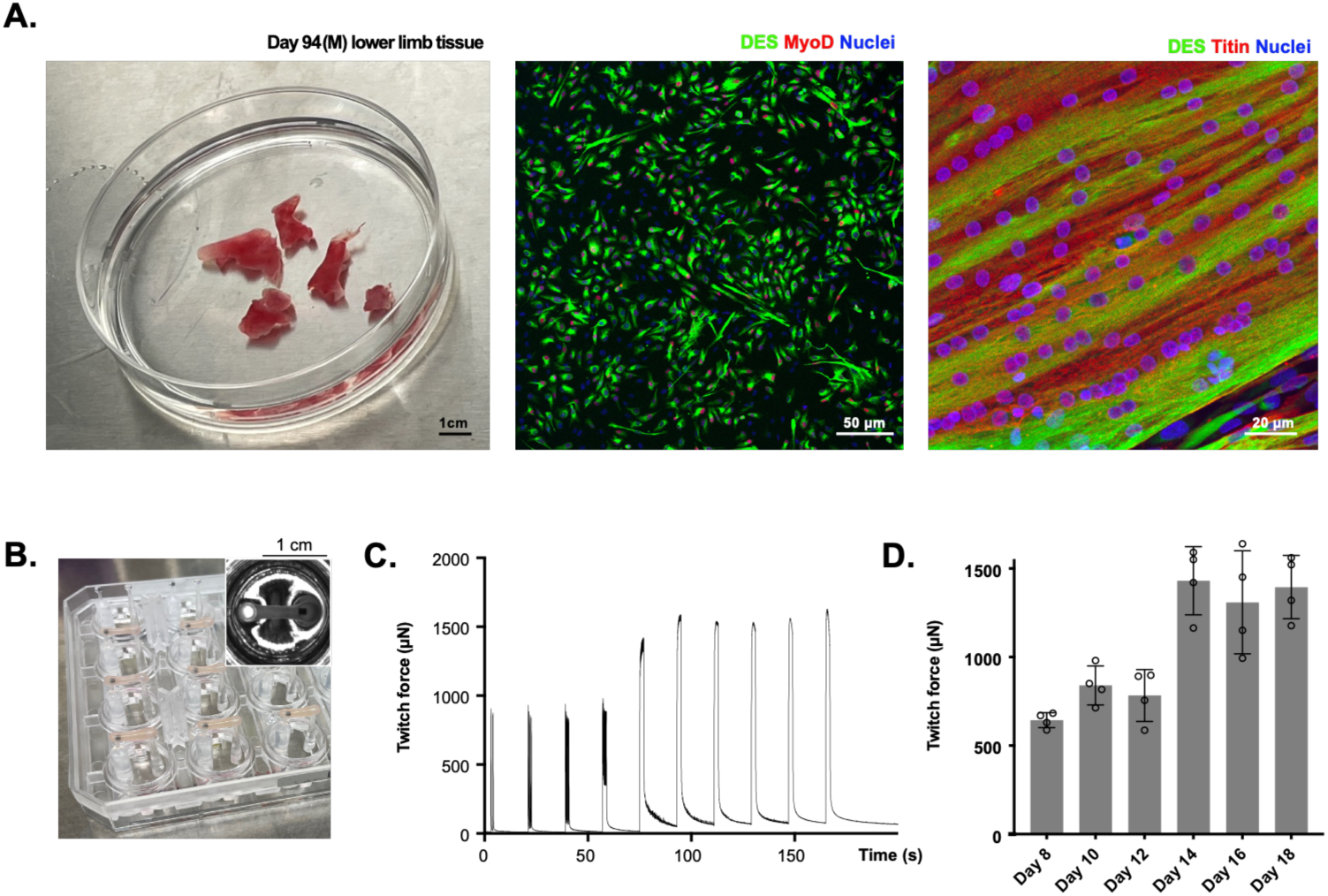
Characterization of human fetal skeletal muscle-derived cells and 3D muscle construct contractility. **(A)** Left, human fetal lower-limb skeletal muscle tissue (PCD 94, male) used for primary skeletal muscle cell (SkM) isolation; scale bar, 1 cm. Middle, primary SkMs stained for desmin (DES, green), MyoD (red) and nuclei (DAPI, blue); scale bar, 50 μm. Right, DES (green), titin (red) and nuclei (DAPI, blue), showing sarcomeric organization; scale bar, 20 μm. **(B)** Mantarray platform (CuriBio): multi-well plate (main) and a single 3D muscle construct anchored between two posts (inset). **(C)** Representative force trace of a 3D SkM construct under electrical stimulation at 1 Hz. **(D)** Peak force (μN) of 3D SkM constructs at days 8-18 after induction of myotube fusion. Mean ± SD with individual data points (n = 3-4 constructs per day).

**Figure S8.**
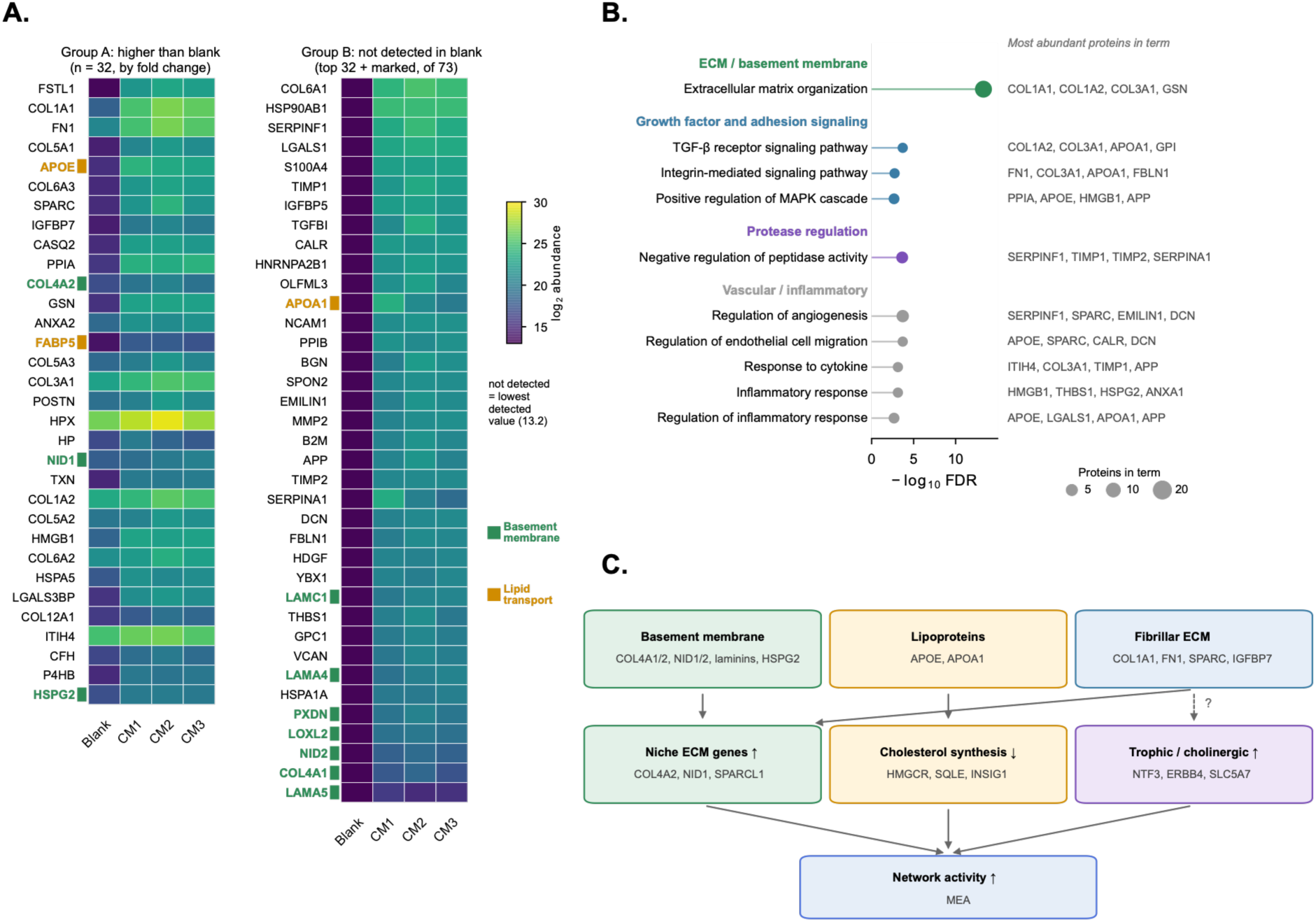
Proteomic composition of skeletal muscle-conditioned medium. Conditioned medium from three independent batches of fetal skeletal myotubes (PCD 94, passage 0; CM1-CM3; 24 h serum-free conditioning after three PBS washes) and unconditioned medium (blank) were analyzed by LC-MS/MS (three technical replicates each; 682 quantified proteins). **(A)** Mean log2 abundance per batch of secreted proteins (UniProt keyword “Secreted”, or signal peptide without a transmembrane segment). Group A, higher in SkMCM than in blank in all three batches (limma, adjusted P < 0.05; 32 secreted of 111 proteins), ordered by mean fold change. Group B, not detected in blank and detected in at least 2 of 3 replicates of every batch (73 secreted of 438 proteins); the 32 most abundant, ordered by abundance, are shown, followed by the remaining basement-membrane (green) and lipid-transport (orange) proteins. Values not detected were set to the lowest detected abundance in the dataset (13.2) before averaging. **(B)** GO Biological Process enrichment of the 105 secreted proteins against the detected proteome (hypergeometric test, Benjamini-Hochberg FDR). Terms with FDR < 0.05 are shown (top 10 after removing terms sharing ≥ 60% of proteins with a higher-ranked term), grouped by theme for display; dot size, number of proteins in the term; right, the four most abundant proteins per term. **(C)** Proposed model linking SkMCM components (panels A, B) to MN transcriptional responses (Fig. 6E, F) and network activity (Fig. 6G). Arrows indicate proposed, untested links; dashed arrow, no corresponding factor identified. Plasma proteins (e.g., hemopexin, haptoglobin) likely reflect carry-over from serum-containing growth medium and were not interpreted as muscle-derived; lipoproteins in C are shown as SkMCM components regardless of origin.

**Table S1.**
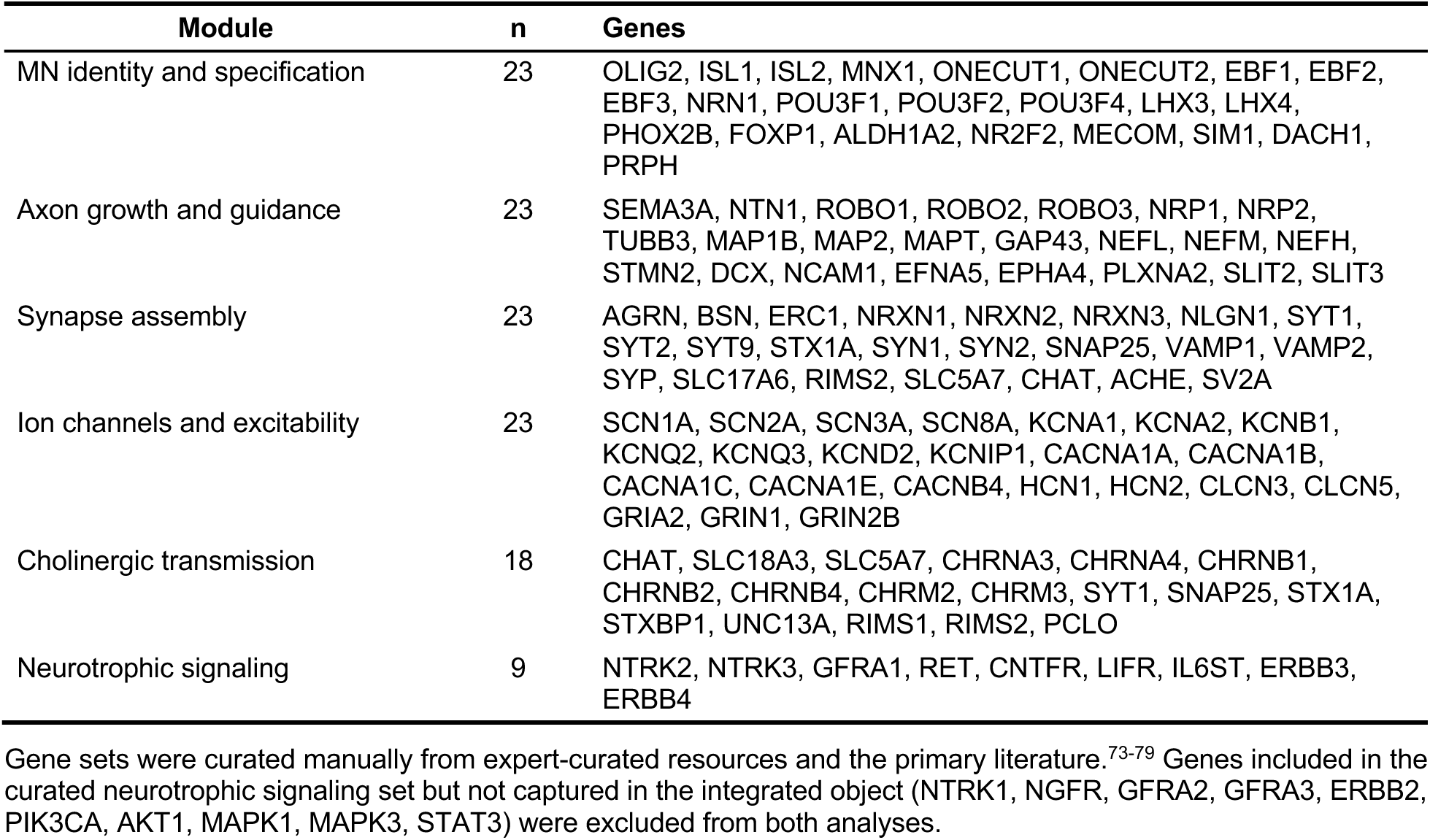
Gene sets used for module-resolved analyses. Genes included in each functional module. The same gene sets were used for the pairwise Spearman correlation matrices (Figure 4D) and the temporal concordance analysis (Figure 5B). n, number of genes analyzed per module. Gene sets were curated manually from expert-curated resources and the primary literature.^73–79^ Genes included in the curated neurotrophic signaling set but not captured in the integrated object (NTRK1, NGFR, GFRA2, GFRA3, ERBB2, PIK3CA, AKT1, MAPK1, MAPK3, STAT3) were excluded from both analyses.

| **Module** | **n** | **Genes** |
|---|---|---|
| MN identity and specification | 23 | OLIG2, ISL1, ISL2, MNX1, ONECUT1, ONECUT2, EBF1, EBF2, EBF3, NRN1, POU3F1, POU3F2, POU3F4, LHX3, LHX4, PHOX2B, FOXP1, ALDH1A2, NR2F2, MECOM, SIM1, DACH1, PRPH |
| Axon growth and guidance | 23 | SEMA3A, NTN1, ROBO1, ROBO2, ROBO3, NRP1, NRP2, TUBB3, MAP1B, MAP2, MAPT, GAP43, NEFL, NEFM, NEFH, STMN2, DCX, NCAM1, EFNA5, EPHA4, PLXNA2, SLIT2, SLIT3 |
| Synapse assembly | 23 | AGRN, BSN, ERC1, NRXN1, NRXN2, NRXN3, NLGN1, SYT1, SYT2, SYT9, STX1A, SYN1, SYN2, SNAP25, VAMP1, VAMP2, SYP, SLC17A6, RIMS2, SLC5A7, CHAT, ACHE, SV2A |
| Ion channels and excitability | 23 | SCN1A, SCN2A, SCN3A, SCN8A, KCNA1, KCNA2, KCNB1, KCNQ2, KCNQ3, KCND2, KCNIP1, CACNA1A, CACNA1B, CACNA1C, CACNA1E, CACNB4, HCN1, HCN2, CLCN3, CLCN5, GRIA2, GRIN1, GRIN2B |
| Cholinergic transmission | 18 | CHAT, SLC18A3, SLC5A7, CHRNA3, CHRNA4, CHRNB1, CHRNB2, CHRNB4, CHRM2, CHRM3, SYT1, SNAP25, STX1A, STXBP1, UNC13A, RIMS1, RIMS2, PCLO |
| Neurotrophic signaling | 9 | NTRK2, NTRK3, GFRA1, RET, CNTFR, LIFR, IL6ST, ERBB3, ERBB4 |

## References

1. Lefebvre, S., Bürglen, L., Reboullet, S., Clermont, O., Burlet, P., Viollet, L., Benichou, B., Cruaud, C., Millasseau, P., Zeviani, M., et al. (1995). Identification and characterization of a spinal muscular atrophy-determining gene. Cell 80, 155–165. 10.1016/0092-8674(95)90460-3.

2. Neumann, M., Sampathu, D.M., Kwong, L.K., Truax, A.C., Micsenyi, M.C., Chou, T.T., Bruce, J., Schuck, T., Grossman, M., Clark, C.M., et al. (2006). Ubiquitinated TDP-43 in frontotemporal lobar degeneration and amyotrophic lateral sclerosis. Science 314, 130–133. 10.1126/science.1134108.

3. Burghes, A.H.M., and Beattie, C.E. (2009). Spinal muscular atrophy: why do low levels of survival motor neuron protein make motor neurons sick? Nat. Rev. Neurosci. 10, 597–609. 10.1038/nrn2670.

4. Reilly, M.M., Murphy, S.M., and Laurá, M. (2011). Charcot-Marie-Tooth disease. J. Peripher. Nerv. Syst. 16, 1–14. 10.1111/j.1529-8027.2011.00324.x.

5. Taylor, J.P., Brown, R.H., Jr., and Cleveland, D.W. (2016). Decoding ALS: from genes to mechanism. Nature 539, 197–206. 10.1038/nature20413.

6. Wichterle, H., Lieberam, I., Porter, J.A., and Jessell, T.M. (2002). Directed differentiation of embryonic stem cells into motor neurons. Cell 110, 385–397. 10.1016/s0092-8674(02)00835-8.

7. Dimos, J.T., Rodolfa, K.T., Niakan, K.K., Weisenthal, L.M., Mitsumoto, H., Chung, W., Croft, G.F., Saphier, G., Leibel, R., Goland, R., et al. (2008). Induced pluripotent stem cells generated from patients with ALS can be differentiated into motor neurons. Science 321, 1218–1221. 10.1126/science.1158799.

8. Chambers, S.M., Fasano, C.A., Papapetrou, E.P., Tomishima, M., Sadelain, M., and Studer, L. (2009). Highly efficient neural conversion of human ES and iPS cells by dual inhibition of SMAD signaling. Nat. Biotechnol. 27, 275–280. 10.1038/nbt.1529.

9. Hu, B.-Y., and Zhang, S.-C. (2009). Differentiation of spinal motor neurons from pluripotent human stem cells. Nat. Protoc. 4, 1295–1304. 10.1038/nprot.2009.127.

10. Amoroso, M.W., Croft, G.F., Williams, D.J., O’Keeffe, S., Carrasco, M.A., Davis, A.R., Roybon, L., Oakley, D.H., Maniatis, T., Henderson, C.E., and Wichterle, H. (2013). Accelerated high-yield generation of limb-innervating motor neurons from human stem cells. J. Neurosci. 33, 574–586. 10.1523/JNEUROSCI.0906-12.2013.

11. Maury, Y., Côme, J., Piskorowski, R.A., Salah-Mohellibi, N., Chevaleyre, V., Peschanski, M., Martinat, C., and Nedelec, S. (2015). Combinatorial analysis of developmental cues efficiently converts human pluripotent stem cells into multiple neuronal subtypes. Nat. Biotechnol. 33, 89–96. 10.1038/nbt.3049.

12. Du, Z.-W., Chen, H., Liu, H., Lu, J., Qian, K., Huang, C.T.-L., Zhong, X., Fan, F., and Zhang, S.-C. (2015). Generation and expansion of highly pure motor neuron progenitors from human pluripotent stem cells. Nat. Commun. 6, 6626. 10.1038/ncomms7626.

13. Ebert, A.D., Yu, J., Rose, F.F., Jr., Mattis, V.B., Lorson, C.L., Thomson, J.A., and Svendsen, C.N. (2009). Induced pluripotent stem cells from a spinal muscular atrophy patient. Nature 457, 277–280. 10.1038/nature07677.

14. Egawa, N., Kitaoka, S., Tsukita, K., Naitoh, M., Takahashi, K., Yamamoto, T., Adachi, F., Kondo, T., Okita, K., Asaka, I., et al. (2012). Drug screening for ALS using patient-specific induced pluripotent stem cells. Sci. Transl. Med. 4, 145ra104. 10.1126/scitranslmed.3004052.

15. Kiskinis, E., Sandoe, J., Williams, L.A., Boulting, G.L., Moccia, R., Wainger, B.J., Han, S., Peng, T., Thams, S., Mikkilineni, S., et al. (2014). Pathways disrupted in human ALS motor neurons identified through genetic correction of mutant SOD1. Cell Stem Cell 14, 781–795. 10.1016/j.stem.2014.03.004.

16. Fujimori, K., Ishikawa, M., Otomo, A., Atsuta, N., Nakamura, R., Akiyama, T., Hadano, S., Aoki, M., Saya, H., Sobue, G., and Okano, H. (2018). Modeling sporadic ALS in iPSC-derived motor neurons identifies a potential therapeutic agent. Nat. Med. 24, 1579–1589. 10.1038/s41591-018-0140-5.

17. Baxi, E.G., Thompson, T., Li, J., Kaye, J.A., Lim, R.G., Wu, J., Ramamoorthy, D., Lima, L., Vaibhav, V., Matlock, A., et al. (2022). Answer ALS, a large-scale resource for sporadic and familial ALS combining clinical and multi-omics data from induced pluripotent cell lines. Nat. Neurosci. 25, 226–237. 10.1038/s41593-021-01006-0.

18. Morimoto, S., Takahashi, S., Ito, D., Daté, Y., Okada, K., Kato, C., Nakamura, S., Ozawa, F., Chyi, C.M., Nishiyama, A., et al. (2023). Phase 1/2a clinical trial in ALS with ropinirole, a drug candidate identified by iPSC drug discovery. Cell Stem Cell 30, 766–780.e9. 10.1016/j.stem.2023.04.017.

19. Smith, A.S.T., Kim, J.H., Chun, C., Gharai, A., Moon, H.W., Kim, E.Y., Nam, S.H., Ha, N., Song, J.Y., Chung, K.W., et al. (2022). HDAC6 inhibition corrects electrophysiological and axonal transport deficits in a human stem cell-based model of Charcot-Marie-Tooth disease (type 2D). Adv. Biol. 6, e2101308. 10.1002/adbi.202101308.

20. Fleming, J.W., McCloskey, M.C., Gray, K., Nash, D.R., Leung, V., Michas, C., Luttrell, S.M., Cavanaugh, C., Mathieu, J., McGuire, S., et al. (2025). An automated platform for simultaneous, longitudinal analysis of engineered neuromuscular tissues for applications in neurotoxin potency testing. Curr. Res. Toxicol. 8, 100218. 10.1016/j.crtox.2025.100218.

21. Nicholas, C.R., Chen, J., Tang, Y., Southwell, D.G., Chalmers, N., Vogt, D., Arnold, C.M., Chen, Y.-J.J., Stanley, E.G., Elefanty, A.G., et al. (2013). Functional maturation of hPSC-derived forebrain interneurons requires an extended timeline and mimics human neural development. Cell Stem Cell 12, 573–586. 10.1016/j.stem.2013.04.005.

22. Stein, J.L., de la Torre-Ubieta, L., Tian, Y., Parikshak, N.N., Hernández, I.A., Marchetto, M.C., Baker, D.K., Lu, D., Hinman, C.R., Lowe, J.K., et al. (2014). A quantitative framework to evaluate modeling of cortical development by neural stem cells. Neuron 83, 69–86. 10.1016/j.neuron.2014.05.035.

23. Studer, L., Vera, E., and Cornacchia, D. (2015). Programming and reprogramming cellular age in the era of induced pluripotency. Cell Stem Cell 16, 591–600. 10.1016/j.stem.2015.05.004.

24. Ho, R., Sances, S., Gowing, G., Amoroso, M.W., O’Rourke, J.G., Sahabian, A., Wichterle, H., Baloh, R.H., Sareen, D., and Svendsen, C.N. (2016). ALS disrupts spinal motor neuron maturation and aging pathways within gene co-expression networks. Nat. Neurosci. 19, 1256–1267. 10.1038/nn.4345.

25. Hergenreder, E., Minotti, A.P., Zorina, Y., Oberst, P., Zhao, Z., Munguba, H., Calder, E.L., Baggiolini, A., Walsh, R.M., Liston, C., et al. (2024). Combined small-molecule treatment accelerates maturation of human pluripotent stem cell-derived neurons. Nat. Biotechnol. 42, 1515–1525. 10.1038/s41587-023-02031-z.

26. Wainger, B.J., Kiskinis, E., Mellin, C., Wiskow, O., Han, S.S.W., Sandoe, J., Perez, N.P., Williams, L.A., Lee, S., Boulting, G., et al. (2014). Intrinsic membrane hyperexcitability of amyotrophic lateral sclerosis patient-derived motor neurons. Cell Rep. 7, 1-11. 10.1016/j.celrep.2014.03.019.

27. Devlin, A.-C., Burr, K., Borooah, S., Foster, J.D., Cleary, E.M., Geti, I., Vallier, L., Shaw, C.E., Chandran, S., and Miles, G.B. (2015). Human iPSC-derived motoneurons harbouring TARDBP or C9ORF72 ALS mutations are dysfunctional despite maintaining viability. Nat. Commun. 6, 5999. 10.1038/ncomms6999.

28. Sances, S., Bruijn, L.I., Chandran, S., Eggan, K., Ho, R., Klim, J.R., Livesey, M.R., Lowry, E., Macklis, J.D., Rushton, D., et al. (2016). Modeling ALS with motor neurons derived from human induced pluripotent stem cells. Nat. Neurosci. 19, 542–553. 10.1038/nn.4273.

29. Naujock, M., Stanslowsky, N., Bufler, S., Naumann, M., Reinhardt, P., Sterneckert, J., Kefalakes, E., Kassebaum, C., Bursch, F., Lojewski, X., et al. (2016). 4-Aminopyridine induced activity rescues hypoexcitable motor neurons from amyotrophic lateral sclerosis patient-derived induced pluripotent stem cells. Stem Cells 34, 1563–1575. 10.1002/stem.2354.

30. Volpato, V., Smith, J., Sandor, C., Ried, J.S., Baud, A., Handel, A., Newey, S.E., Wessely, F., Attar, M., Whiteley, E., et al. (2018). Reproducibility of molecular phenotypes after long-term differentiation to human iPSC-derived neurons: a multi-site omics study. Stem Cell Reports 11, 897–911. 10.1016/j.stemcr.2018.08.013.

31. Handel, A.E., Chintawar, S., Lalic, T., Whiteley, E., Vowles, J., Giustacchini, A., Argoud, K., Sopp, P., Nakanishi, M., Bowden, R., et al. (2016). Assessing similarity to primary tissue and cortical layer identity in induced pluripotent stem cell-derived cortical neurons through single-cell transcriptomics. Hum. Mol. Genet. 25, 989–1000. 10.1093/hmg/ddv637.

32. Vera, E., Bosco, N., and Studer, L. (2016). Generating late-onset human iPSC-based disease models by inducing neuronal age-related phenotypes through telomerase manipulation. Cell Rep. 17, 1184–1192. 10.1016/j.celrep.2016.09.062.

33. Miller, J.D., Ganat, Y.M., Kishinevsky, S., Bowman, R.L., Liu, B., Tu, E.Y., Mandal, P.K., Vera, E., Shim, J.-W., Kriks, S., et al. (2013). Human iPSC-based modeling of late-onset disease via progerin-induced aging. Cell Stem Cell 13, 691–705. 10.1016/j.stem.2013.11.006.

34. Mertens, J., Paquola, A.C.M., Ku, M., Hatch, E., Böhnke, L., Ladjevardi, S., McGrath, S., Campbell, B., Lee, H., Herdy, J.R., et al. (2015). Directly reprogrammed human neurons retain aging-associated transcriptomic signatures and reveal age-related nucleocytoplasmic defects. Cell Stem Cell 17, 705–718. 10.1016/j.stem.2015.09.001.

35. Chun, C., Lee, J.H., Bothwell, M., Nghiem, P., Smith, A.S.T., and Mack, D.L. (2024). Human motor neurons elicit pathological hallmarks of ALS and reveal potential biomarkers of the disease in response to prolonged IFNγ exposure. J. Neurosci. 44, e1787232024. 10.1523/JNEUROSCI.1787-23.2024.

36. Smith, A.S.T., Chun, C., Hesson, J., Mathieu, J., Valdmanis, P.N., Mack, D.L., Choi, B.-O., Kim, D.-H., and Bothwell, M. (2021). Human induced pluripotent stem cell-derived TDP-43 mutant neurons exhibit consistent functional phenotypes across multiple gene-edited lines despite transcriptomic and splicing discrepancies. Front. Cell Dev. Biol. 9, 728707. 10.3389/fcell.2021.728707.

37. Roberts, B., Haupt, A., Tucker, A., Grancharova, T., Arakaki, J., Fuqua, M.A., Nelson, A., Hookway, C., Ludmann, S.A., Mueller, I.A., et al. (2017). Systematic gene tagging using CRISPR/Cas9 in human stem cells to illuminate cell organization. Mol. Biol. Cell 28, 2854–2874. 10.1091/mbc.E17-03-0209.

38. Tian, R., Gachechiladze, M.A., Ludwig, C.H., Laurie, M.T., Hong, J.Y., Nathaniel, D., Prabhu, A.V., Fernandopulle, M.S., Patel, R., Abshari, M., et al. (2019). CRISPR interference-based platform for multimodal genetic screens in human iPSC-derived neurons. Neuron 104, 239–255.e12. 10.1016/j.neuron.2019.07.014.

39. Viana, M.P., Chen, J., Knijnenburg, T.A., Vasan, R., Yan, C., Arakaki, J.E., Bailey, M., Berry, B., Borensztejn, A., Brown, E.M., et al. (2023). Integrated intracellular organization and its variations in human iPS cells. Nature 613, 345–354. 10.1038/s41586-022-05563-7.

40. Pardo-Palacios, F.J., Wang, D., Reese, F., Diekhans, M., Carbonell-Sala, S., Williams, B., Loveland, J.E., De María, M., Adams, M.S., Balderrama-Gutierrez, G., et al. (2024). Systematic assessment of long-read RNA-seq methods for transcript identification and quantification. Nat. Methods 21, 1349–1363. 10.1038/s41592-024-02298-3.

41. Rayon, T., Maizels, R.J., Barrington, C., and Briscoe, J. (2021). Single-cell transcriptome profiling of the human developing spinal cord reveals a conserved genetic programme with human-specific features. Development 148, dev199711. 10.1242/dev.199711.

42. Andersen, J., Thom, N., Shadrach, J.L., Chen, X., Onesto, M.M., Amin, N.D., Yoon, S.-J., Li, L., Greenleaf, W.J., Müller, F., et al. (2023). Single-cell transcriptomic landscape of the developing human spinal cord. Nat. Neurosci. 26, 902–914. 10.1038/s41593-023-01311-w.

43. Mauch, D.H., Nägler, K., Schumacher, S., Göritz, C., Müller, E.-C., Otto, A., and Pfrieger, F.W. (2001). CNS synaptogenesis promoted by glia-derived cholesterol. Science 294, 1354–1357. 10.1126/science.294.5545.1354.

44. Patel, T., Hammelman, J., Aziz, S., Jang, S., Closser, M., Michaels, T.L., Blum, J.A., Gifford, D.K., and Wichterle, H. (2022). Transcriptional dynamics of murine motor neuron maturation in vivo and in vitro. Nat. Commun. 13, 5427. 10.1038/s41467-022-33022-4.

45. Solomon, E., Davis-Anderson, K., Hovde, B., Micheva-Viteva, S., Harris, J.F., Twary, S., and Iyer, R. (2021). Global transcriptome profile of the developmental principles of in vitro iPSC-to-motor neuron differentiation. BMC Mol. Cell Biol. 22, 13. 10.1186/s12860-021-00343-z.

46. Huh, C.J., Zhang, B., Victor, M.B., Dahiya, S., Batista, L.F.Z., Horvath, S., and Yoo, A.S. (2016). Maintenance of age in human neurons generated by microRNA-based neuronal conversion of fibroblasts. eLife 5, e18648. 10.7554/eLife.18648.

47. Mertens, J., Herdy, J.R., Traxler, L., Schafer, S.T., Schlachetzki, J.C.M., Böhnke, L., Reid, D.A., Lee, H., Zangwill, D., Fernandes, D.P., et al. (2021). Age-dependent instability of mature neuronal fate in induced neurons from Alzheimer’s patients. Cell Stem Cell 28, 1533–1548.e6. 10.1016/j.stem.2021.04.004.

48. Lee, S.-K., and Pfaff, S.L. (2003). Synchronization of neurogenesis and motor neuron specification by direct coupling of bHLH and homeodomain transcription factors. Neuron 38, 731–745. 10.1016/S0896-6273(03)00296-4.

49. Mazzoni, E.O., Mahony, S., Closser, M., Morrison, C.A., Nedelec, S., Williams, D.J., An, D., Gifford, D.K., and Wichterle, H. (2013). Synergistic binding of transcription factors to cell-specific enhancers programs motor neuron identity. Nat. Neurosci. 16, 1219–1227. 10.1038/nn.3467.

50. Cho, H.-H., Cargnin, F., Kim, Y., Lee, B., Kwon, R.-J., Nam, H., Shen, R., Barnes, A.P., Lee, J.W., Lee, S., and Lee, S.-K. (2014). Isl1 directly controls a cholinergic neuronal identity in the developing forebrain and spinal cord by forming cell type-specific complexes. PLoS Genet. 10, e1004280. 10.1371/journal.pgen.1004280.

51. Lee, S., Cuvillier, J.M., Lee, B., Shen, R., Lee, J.W., and Lee, S.-K. (2012). Fusion protein Isl1-Lhx3 specifies motor neuron fate by inducing motor neuron genes and concomitantly suppressing the interneuron programs. Proc. Natl. Acad. Sci. USA 109, 3383–3388. 10.1073/pnas.1114515109.

52. Ribera, A.B., and Spitzer, N.C. (1989). A critical period of transcription required for differentiation of the action potential of spinal neurons. Neuron 2, 1055–1062. 10.1016/0896-6273(89)90229-8.

53. Martin-Caraballo, M., and Dryer, S.E. (2002). Activity- and target-dependent regulation of large-conductance Ca2+-activated K+ channels in developing chick lumbar motoneurons. J. Neurosci. 22, 73–81. 10.1523/JNEUROSCI.22-01-00073.2002.

54. Martin-Caraballo, M., and Dryer, S.E. (2002). Glial cell line-derived neurotrophic factor and target-dependent regulation of large-conductance KCa channels in developing chick lumbar motoneurons. J. Neurosci. 22, 10201–10208. 10.1523/JNEUROSCI.22-23-10201.2002.

55. Spitzer, N.C. (2006). Electrical activity in early neuronal development. Nature 444, 707–712. 10.1038/nature05300.

56. Wapinski, O.L., Vierbuchen, T., Qu, K., Lee, Q.Y., Chanda, S., Fuentes, D.R., Giresi, P.G., Ng, Y.H., Marro, S., Neff, N.F., et al. (2013). Hierarchical mechanisms for direct reprogramming of fibroblasts to neurons. Cell 155, 621–635. 10.1016/j.cell.2013.09.028.

57. Raposo, A.A.S.F., Vasconcelos, F.F., Drechsel, D., Marie, C., Johnston, C., Dolle, D., Bithell, A., Gillotin, S., van den Berg, D.L.C., Ettwiller, L., et al. (2015). Ascl1 coordinately regulates gene expression and the chromatin landscape during neurogenesis. Cell Rep. 10, 1544–1556. 10.1016/j.celrep.2015.02.025.

58. Pataskar, A., Jung, J., Smialowski, P., Noack, F., Calegari, F., Straub, T., and Tiwari, V.K. (2016). NeuroD1 reprograms chromatin and transcription factor landscapes to induce the neuronal program. EMBO J. 35, 24–45. 10.15252/embj.201591206.

59. Aydin, B., Kakumanu, A., Rossillo, M., Moreno-Estellés, M., Garipler, G., Ringstad, N., Flames, N., Mahony, S., and Mazzoni, E.O. (2019). Proneural factors Ascl1 and Neurog2 contribute to neuronal subtype identities by establishing distinct chromatin landscapes. Nat. Neurosci. 22, 897–908. 10.1038/s41593-019-0399-y.

60. Păun, O., Tan, Y.X., Patel, H., Strohbuecker, S., Ghanate, A., Cobolli-Gigli, C., Llorian Sopena, M., Gerontogianni, L., Goldstone, R., Ang, S.-L., et al. (2023). Pioneer factor ASCL1 cooperates with the mSWI/SNF complex at distal regulatory elements to regulate human neural differentiation. Genes Dev. 37, 218–242. 10.1101/gad.350269.122.

61. Rodríguez-Tébar, A., and Barde, Y.-A. (1988). Binding characteristics of brain-derived neurotrophic factor to its receptors on neurons from the chick embryo. J. Neurosci. 8, 3337–3342. 10.1523/JNEUROSCI.08-09-03337.1988.

62. Henderson, C.E., Camu, W., Mettling, C., Gouin, A., Poulsen, K., Karihaloo, M., Rullamas, J., Evans, T., McMahon, S.B., Armanini, M.P., et al. (1993). Neurotrophins promote motor neuron survival and are present in embryonic limb bud. Nature 363, 266–270. 10.1038/363266a0.

63. Dechant, G., Biffo, S., Okazawa, H., Kolbeck, R., Pottgiesser, J., and Barde, Y.-A. (1993). Expression and binding characteristics of the BDNF receptor chick trkB. Development 119, 545–558. 10.1242/dev.119.2.545.

64. Shinohara, H., Naora, H., Hashimoto, R., Hatta, T., and Tanaka, O. (1990). Development of the innervation pattern in the upper limb of staged human embryos. Acta Anat. 138, 265–269. 10.1159/000146950.

65. Juntunen, J., and Teräväinen, H. (1972). Structural development of myoneural junctions in the human embryo. Histochemie 32, 107–112. 10.1007/BF00303726.

66. Fidzianska, A. (1980). Human ontogenesis. II. Development of the human neuromuscular junction. J. Neuropathol. Exp. Neurol. 39, 606–615. 10.1097/00005072-198009000-00009.

67. Smith, A.S.T., Luttrell, S.M., Dupont, J.-B., Gray, K., Lih, D., Fleming, J.W., Cunningham, N.J., Jepson, S., Hesson, J., Mathieu, J., et al. (2022). High-throughput, real-time monitoring of engineered skeletal muscle function using magnetic sensing. J. Tissue Eng. 13, 20417314221122127. 10.1177/20417314221122127.

68. Berry, B.J., Luttrell, S.M., Moerk, C.T., Macadangdang, J., Perez, J., Gray, K., Ghazizadeh, H., Kharoufeh, S., Nelsen, B., and Geisse, N.A. (2023). Preclinical drug testing in scalable 3D engineered muscle tissues. J. Vis. Exp. 194, e64399. 10.3791/64399.

69. Hughes, C.S., Moggridge, S., Müller, T., Sorensen, P.H., Morin, G.B., and Krijgsveld, J. (2019). Single-pot, solid-phase-enhanced sample preparation for proteomics experiments. Nat. Protoc. 14, 68–85. 10.1038/s41596-018-0082-x.

70. Kong, A.T., Leprevost, F.V., Avtonomov, D.M., Mellacheruvu, D., and Nesvizhskii, A.I. (2017). MSFragger: ultrafast and comprehensive peptide identification in mass spectrometry-based proteomics. Nat. Methods 14, 513–520. 10.1038/nmeth.4256.

71. Demichev, V., Messner, C.B., Vernardis, S.I., Lilley, K.S., and Ralser, M. (2020). DIA-NN: neural networks and interference correction enable deep proteome coverage in high throughput. Nat. Methods 17, 41–44. 10.1038/s41592-019-0638-x.

72. Ritchie, M.E., Phipson, B., Wu, D., Hu, Y., Law, C.W., Shi, W., and Smyth, G.K. (2015). limma powers differential expression analyses for RNA-sequencing and microarray studies. Nucleic Acids Res. 43, e47. 10.1093/nar/gkv007.

73. Jessell, T.M. (2000). Neuronal specification in the spinal cord: inductive signals and transcriptional codes. Nat. Rev. Genet. 1, 20–29. 10.1038/35049541.

74. Kanning, K.C., Kaplan, A., and Henderson, C.E. (2010). Motor neuron diversity in development and disease. Annu. Rev. Neurosci. 33, 409–440. 10.1146/annurev.neuro.051508.135722.

75. Eiden, L.E. (1998). The cholinergic gene locus. J. Neurochem. 70, 2227–2240. 10.1046/j.1471-4159.1998.70062227.x.

76. Kolodkin, A.L., and Tessier-Lavigne, M. (2011). Mechanisms and molecules of neuronal wiring: a primer. Cold Spring Harb. Perspect. Biol. 3, a001727. 10.1101/cshperspect.a001727.

77. Koopmans, F., van Nierop, P., Andres-Alonso, M., Byrnes, A., Cijsouw, T., Coba, M.P., Cornelisse, L.N., Farrell, R.J., Goldschmidt, H.L., Howrigan, D.P., et al. (2019). SynGO: an evidence-based, expert-curated knowledge base for the synapse. Neuron 103, 217–234.e4. 10.1016/j.neuron.2019.05.002.

78. Alexander, S.P.H., Mathie, A.A., Peters, J.A., Veale, E.L., Striessnig, J., Kelly, E., Armstrong, J.F., Faccenda, E., Harding, S.D., Davies, J.A., et al. (2023). The concise guide to PHARMACOLOGY 2023/24: Ion channels. Br. J. Pharmacol. 180, S145–S222. 10.1111/bph.16178.

79. Huang, E.J., and Reichardt, L.F. (2003). Trk receptors: roles in neuronal signal transduction. Annu. Rev. Biochem. 72, 609–642. 10.1146/annurev.biochem.72.121801.161629.

